# External state programs shape the structure and trajectory of metastatic melanoma

**DOI:** 10.64898/2026.12.09.772114

**Authors:** Jackson A. Weir, Chun Wai Wong, DK Alakwe, Yunhao Bai, Guillermo Barreto Corona, Qiyu Gong, Julianne Wu, Daniel A. Kabanovsky, Baolin Liu, Yonit Krebs, Dawei Sun, Julie Laffy, William A. Michaud, Aleigha R. Lawless, Tatyana Sharova, Ryan J. Sullivan, Sonia Cohen, Genevieve M. Boland, Eric S. Lander, Moshe Sade-Feldman, Nir Hacohen, Fei Chen

## Abstract

Cellular function in tumors is governed not only by cell-intrinsic molecular programs, but by the collective signaling environments of surrounding niches. Using Slide-tags single-nucleus spatial transcriptomics in human metastatic melanoma, we identified six recurrent hubs and 19 external state programs (ESPs) of spatially coordinated ligand expression. We also generated a response signature dictionary by treating primary fibroblasts with selected ESP ligands. The T cell exclusion hub was enriched for myeloid- and tumor-associated ESPs, with SPP1+ macrophages and POSTN+ fibroblasts concentrated near neural-crest-like melanoma cells. To investigate how these signals influence melanoma cells, we connected our dataset to 56 external resources in an AI agent-driven Melanoma Discovery Environment. Cross-dataset analyses and experimental validation showed that POSTN promotes melanoma de-differentiation and SPP1 protects melanoma cells from IFNγ- and TNFα-induced growth inhibition. Together, spatial profiling, ESPs, and agent-driven analysis provide a generalizable framework for linking multicellular signaling environments to cell state and function.

## INTRODUCTION

Tumors are complex multicellular ecosystems in which malignant, immune, and stromal cells interact to shape cancer progression and therapeutic response. The development of single-cell genomics has revealed remarkable diversity within each of these cellular compartments, identifying distinct cellular states associated with immune activation, immunosuppression, and malignant progression^1,2^. However, cellular function is not determined by intrinsic state alone. Spatial profiling studies have identified recurrent neighborhoods of interacting cells associated with patient outcomes^3–5^. Metastatic melanoma provides a compelling setting to investigate these interactions, as immune checkpoint blockade has transformed treatment, yet many patients fail to achieve durable disease control^6,7^. Within individual tumors, immune-infiltrated regions can coexist with regions of immune exclusion^8^. Understanding the molecular interactions that connect diverse cellular states to their spatial organization is central to understanding antitumor immunity.

Recent advances in spatial genomics provide an opportunity to investigate these interactions by connecting fine-grained cellular states with their spatial organization within tissues. New high-molecular-resolution technologies such as Slide-tags combine the transcriptomic depth of single-cell RNA sequencing with spatial coordinates, enabling detailed internal cell states to be mapped onto multicellular niches^9^. Cells within these niches exist in complex signaling environments composed of cytokines, chemokines, growth factors, and other secreted molecules produced by surrounding cells. These signaling factors likely act in combination to influence cellular states and coordinate the organization of multicellular structures^10^. We introduce the concept of external state programs (ESPs), defined as sets of ligands that spatially co-vary across cellular neighborhoods, reflecting coordinated signaling activities across multiple cell types. Analogous to internal transcriptional programs that describe the molecular functions of individual cells, external state programs capture the collective signaling activities of multicellular communities. We propose that ESPs provide a molecular link between internal cellular states and multicellular tissue hubs, offering a way to investigate how intercellular signaling shapes both the state and spatial organization of cells within tissues.

We place ESPs at the center of a conceptual framework for analyzing spatial transcriptomics data, connecting cellular states and neighborhood organization to ligand perturbations and cross-dataset investigation. Here, we apply this framework to more than 1.5 million cells across 35 sections of metastatic melanoma from 19 patients, profiled using Slide-tags and complementary spatial technologies. The framework comprises five primary pillars summarized below:

1. Resolve cellular states and their multicellular hubs. Here, we identified six multicellular hubs, including a T cell exclusion hub containing POSTN+ fibroblasts alongside distinct SPP1+ and GPNMB+ macrophage populations.
2. Define ESPs that capture spatially coordinated ligand expression and relate them to their cellular sources and spatial hubs. Here, we defined 19 ESPs that integrated functionally related ligands from different cell types, distinguishing the ligand environments of lymphocyte-rich hubs from those of immune-excluded hubs.
3. Relate local signaling environments and multicellular hubs to cell-state variation. Here, we mapped ESPs and cellular neighborhoods along an inferred neural crest de-differentiation trajectory in melanoma. Cells further along the trajectory occupied neighborhoods enriched for SPP1+ macrophages and POSTN+ fibroblasts and depleted of tumor-reactive CD8 T cells.
4. Nominate ligands from ESPs for perturbation and map the resulting response signatures back onto the spatial data. Here, we selected ligands from ESPs enriched around POSTN+ fibroblasts and profiled ligand-treated primary human melanoma fibroblasts by single-cell RNA-seq to build a dictionary of ligand response signatures. Ligands from the same ESP elicited related responses, and individual ligands induced different components of the POSTN+ fibroblast program.
5. Build focused discovery environments in which AI agents can refine hypotheses across independent datasets and interpret perturbation results. Here, we connected our spatial melanoma dataset to 56 external resources in the Melanoma Discovery Environment. Cross-dataset analysis led the agent to propose that POSTN, a ligand enriched around de-differentiated malignant cells, could promote melanoma de-differentiation. We evaluated this prediction using bulk RNA-seq data from melanoma cells we treated with POSTN and found that POSTN increased expression of neural crest-like genes.

This framework uses ESPs to connect the molecular states of individual cells with the signaling environments produced by their neighbors. Integrating these spatial measurements with experimentally defined ligand response signatures and agent-driven analyses of independent datasets provides a systematic approach to identify candidate interactions, evaluate their effects, and refine hypotheses about the organization and function of multicellular tissues.

## RESULTS

### Landscape of immune and stromal hubs in metastatic melanoma

To study the cellular diversity and tissue architecture of metastatic melanoma, we generated a high-resolution spatial transcriptomics dataset of human metastatic melanoma, profiling over 1.5 million cells across 35 tissue sections from 23 tumor resections and 19 patients (Figure 1A). The cohort included fresh-frozen and formalin-fixed paraffin-embedded (FFPE) sections profiled with Slide-tags and Visium HD. The metadata for these samples, and the data underlying each subsequent figure, can be explored through our interactive data portal. We primarily used Slide-tags 5’ snRNA-seq (n = 28 sections), which combines single-nucleus whole-transcriptome profiling with spatial coordinates, enabling de novo cell-state discovery without a single-cell reference or image-based segmentation^9^. Slide-tags recovered more genes and UMIs per cell in both tissue preparations (Figure S1A-B) and more clearly resolved broad cell types and CD8 T cell states in a same-block comparison (Figure S1C-G). To assess the importance of transcriptomic depth for resolving spatial variation in cell state, we regressed CD8 T cell gene expression against local malignant cell density. Slide-tags revealed an exhaustion-associated response in CD8 T cells within more malignant-cell-dense neighborhoods (581 genes at FDR < 0.05, n = 1,231 CD8 T cells), including increased expression of *HAVCR2*, *TOX*, *CD38*, and *ENTPD1*. The corresponding Visium HD analysis detected few expression changes (4 genes at FDR < 0.05, n = 139 CD8 T cells) and did not resolve this exhaustion-associated pattern (Figure S1H). Although Slide-tags recovered only a fraction of the nuclei segmented in adjacent Visium HD sections (up to 22% for 5’ snRNA-seq and 73% for FFPE), our central questions required resolving fine-grained cell states and their relationships to local signaling environments. These results indicate that transcriptomic depth is important for detecting spatially associated variation in immune cell states. We therefore focused subsequent analyses on the Slide-tags data to characterize the spatial organization of fine-grained cell states and their local signaling environments.

**Figure 1.**
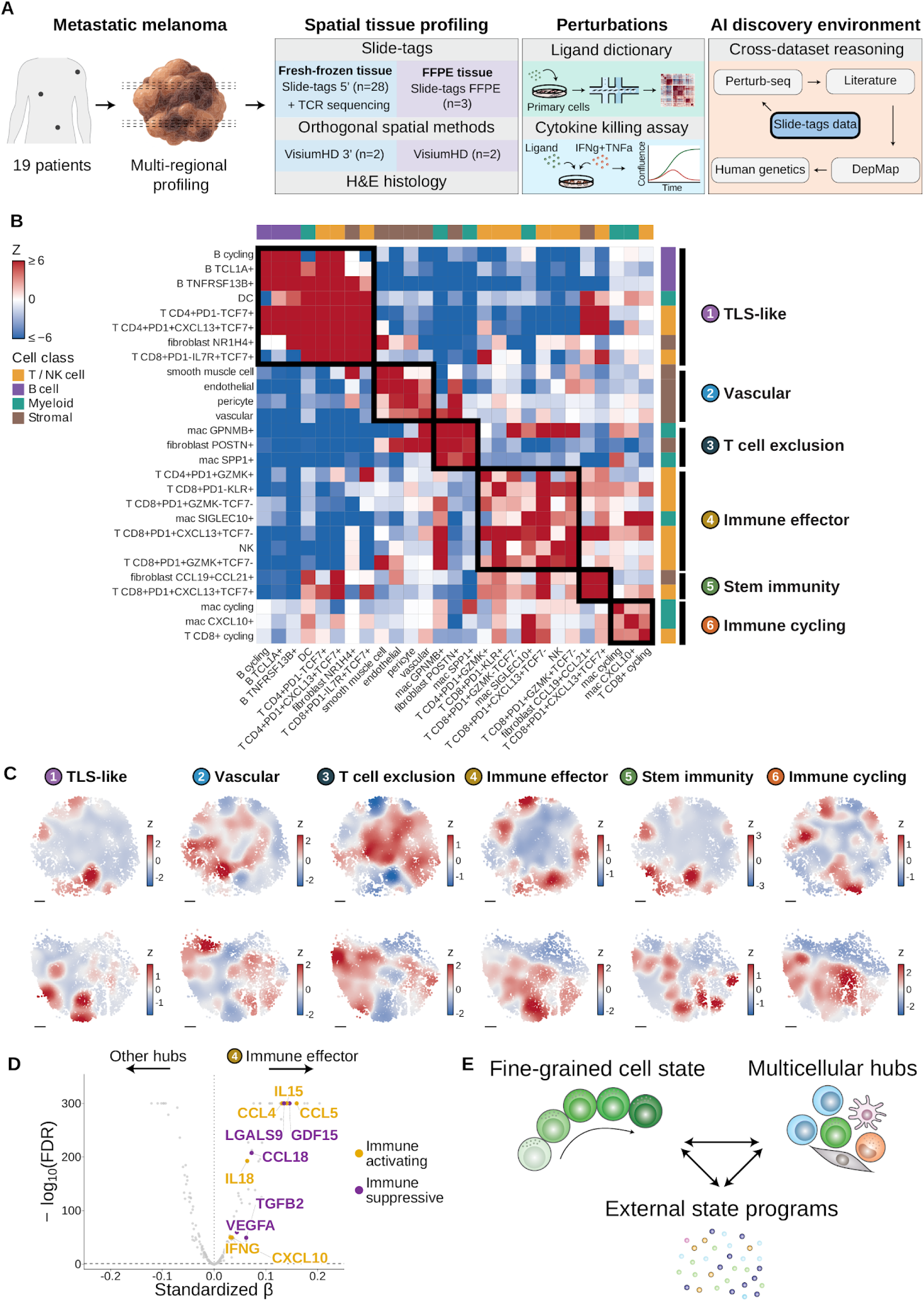
Spatial profiling of human metastatic melanoma resolves recurrent multicellular hubs. (A) Study overview. (B) Spatial co-enrichment of non-malignant cell types in the fresh-frozen Slide-tags cohort. For each center cell type (columns), the enrichment of each neighbor cell type (rows) within 300 µm is shown as a z-score against within-sample permutations of cell-type labels, capped at ±6. The 27 cell types that belong to the six hubs are shown, out of 39 tested. (C) Spatial maps of the six hub scores in samples s15 (top) and s19 (bottom). Each cell’s hub score is a z-score comparing the number of cells of the hub’s cell types within 300 µm to the number expected from the sample’s own cell type composition, averaged across the hub’s cell types. This score is then smoothed over neighboring cells. Scale bars are 500 µm. (D) Neighborhood ligands associated with the immune effector hub. Points show standardized coefficients from linear models of immune effector hub proportion score on each ligand’s neighborhood expression across non-malignant cells, with sample as a fixed effect. Labeled ligands are colored as immune activating or immune suppressive. The dashed line marks a Benjamini-Hochberg FDR of 0.05. (E) Schematic of the three layers of analysis central to the manuscript.

We used the Slide-tags 5’ snRNA-seq samples to annotate cell types at high cell state resolution and reveal the landscape of spatial immune hubs in metastatic melanoma (Figure S2A-F). A spatial permutation testing framework for pairwise enrichment of each cell state revealed six spatial hubs in metastatic melanoma (Figure 1B, Figure S3, Figure S4A). Briefly, for every pair of non-malignant cell states, we compared the composition of each cell’s neighbors within 300 µm to that expected from shuffling cell state labels within each section, and hierarchically clustered the resulting pairwise enrichment z-scores to group co-enriched states into hubs. Malignant cells were excluded prior to neighborhood composition calculation so that the hubs reflect the organization of the immune and stromal compartments rather than tumor cell abundance. The cell-cell enrichments we describe are consistent across spatial distances (median Pearson r = 0.97) and across samples, and are largely robust to single-patient hold-outs (median Pearson r = 0.99 with the full-cohort enrichment matrix) (Figure S4B-D).

We identified four lymphocyte-enriched immune hubs that differed in the functional states and organization of their constituent immune cells. These included the tertiary lymphoid structure (TLS)-like hub (hub #1), stem-immunity hub (hub #5), immune effector hub (hub #4), and immune cycling hub (hub #6). The TLS-like hub consisted of three B cell states, PD1-TCF7+ CD4 T cells, stem-like tumor-reactive CD4 T cells, dendritic cells, NR1H4+ fibroblasts, and memory CD8 T cells. The stem-immunity hub was composed of stem-like tumor-reactive CD8 T cells and CCL19+ fibroblasts, a pairing we previously associated with immunotherapy response in lung cancer^5^. The immune cycling hub consisted of cycling CD8 T cells, CXCL10+ macrophages, and cycling macrophages. Finally, the immune effector hub consisted of SIGLEC10+ macrophages, tumor-reactive CD8 T cells, NK cells, and four additional T cell states. Although we saw enrichment between the stem-like tumor-reactive CD8 T cells and some of the members of the TLS-like hub (dendritic cells and CD4 T cells), we did not observe the strong co-localization with B cells that we recently reported in renal cell carcinoma^11^.

The two remaining spatial hubs we identified were largely depleted of lymphocytes: the vascular hub (hub #2) and the T cell exclusion hub (hub #3). Their hub scores were positively correlated across the cohort (Pearson r = 0.30, p < 10^-300^) (Figure 1C, Figure S4E). The vascular hub consisted of vasculature-associated stromal cells including endothelial cells, vascular cells, smooth muscle cells, and pericytes. The T cell exclusion hub consisted of SPP1+ macrophages, GPNMB+ macrophages, and POSTN+ fibroblasts. The T cell exclusion hub was generally depleted of lymphocytes (lymphocyte neighbors depleted in 20/21 samples). It resembled niches reported in other tumor types, in which tumor-associated macrophages co-occur with activated fibroblasts in T cell-excluded regions and which are generally associated with poor patient outcomes^12–16^. Together, these analyses reveal six recurrent multicellular architectures in metastatic melanoma, with distinct cellular environments associated with stem-like immunity, immune effector function, proliferation, and T cell exclusion. These observations raised the question of how signals produced by the constituent immune and stromal cells, together with signals from the surrounding malignant compartment, may contribute to the organization and functional specialization of these hubs.

### External state programs are sets of spatially co-varying ligands

The association of distinct immune cell states with specific macrophage and fibroblast populations suggested that these hubs may be characterized by distinct local signaling environments. To identify candidate signals in these environments, we characterized the ligand-encoding genes enriched in each immune hub. We inferred local secreted ligand levels by summing the expression of ligand genes from spatially neighboring cells and asked which neighborhood ligands were enriched in immune effector hubs. Within the immune effector hub, classically immune-activating ligands, including IL15, IL18, IFNG, and CXCL10, coexisted with immunosuppressive ligands, including GDF15, TGFB2, and CCL18 (Figure 1D). Thus, even within a single multicellular hub, cells are exposed to a complex mixture of potentially opposing signals. Given this, we wondered if the external ligand environments of cells could be decomposed into distinct ligand programs that separate coordinated multicellular signaling functions like immune activation from other functions like immune suppression.

We reasoned that the same approaches used to identify coordinated transcriptional programs within individual cells could be extended to characterize coordinated signaling environments across multicellular neighborhoods. Transcriptional programs have proven to be a valuable way to think about decomposing the high-dimensional expression of cells into programs that represent central cellular functions while helping to overcome the sparsity of single-cell RNA-seq data^17,18^. Internal state transcriptional programs are effectively defined as groups of genes that co-vary in their expression across cells^19,20^. In T cells, for example, this approach can de-convolve the genes involved in the cytotoxic function of a T cell from the genes involved in T cell exhaustion within the same population^21^. Similarly, intercellular communication is not mediated by individual ligands in isolation, but by complex combinations of signaling molecules produced by multiple neighboring cells that collectively influence cellular behavior. We therefore define external state programs (ESPs) as sets of ligands whose expression co-varies across spatial neighborhoods. In contrast to cell-intrinsic transcriptional programs, which capture coordinated functions within individual cells, ESPs describe the collective signaling environment generated by multiple surrounding cells. By aggregating spatially coordinated signals, ESPs may also improve the detection and interpretation of sparsely expressed ligands, providing a framework for connecting individual cell states to their multicellular hubs (Figure 1E).

To identify ESPs, we constructed a cell-by-neighborhood ligand expression matrix by aggregating the ligand expression from the 50 nearest neighbors of each cell (Figure 2A). The median distance to the 50th neighbor was 126 µm, a length scale consistent with experimentally measured ranges of cytokine-mediated cell-cell communication (Figure S5A)^22^. We then applied consensus non-negative matrix factorization (cNMF) to decompose this matrix and identified 19 stable external state programs (stability = 0.71 across 200 cNMF replicates) (Figure 2B, Figure S5B)^20^. This approach took spatially co-varying ligands, some of them sparsely expressed, and grouped them together into functionally meaningful programs. For example, the top ligands for ESP8 are involved in lymphoid tissue organization, including CCL19, LTA, LTB, and IL2 (Figure 2C-D). CCL19 came primarily from fibroblasts (88% of neighborhood CCL19 supply), IL2 primarily from T cells (93%), and LTA and LTB came from both T cells and B cells (71% and 70% from T cells, 18% and 22% from B cells). Most programs are composed of ligands expressed by different cell types (Figure S6). Thus, a single ESP can integrate ligands produced by distinct cell types, capturing multicellular signaling environments that cannot be represented by the transcriptional programs of any individual cell population.

**Figure 2.**
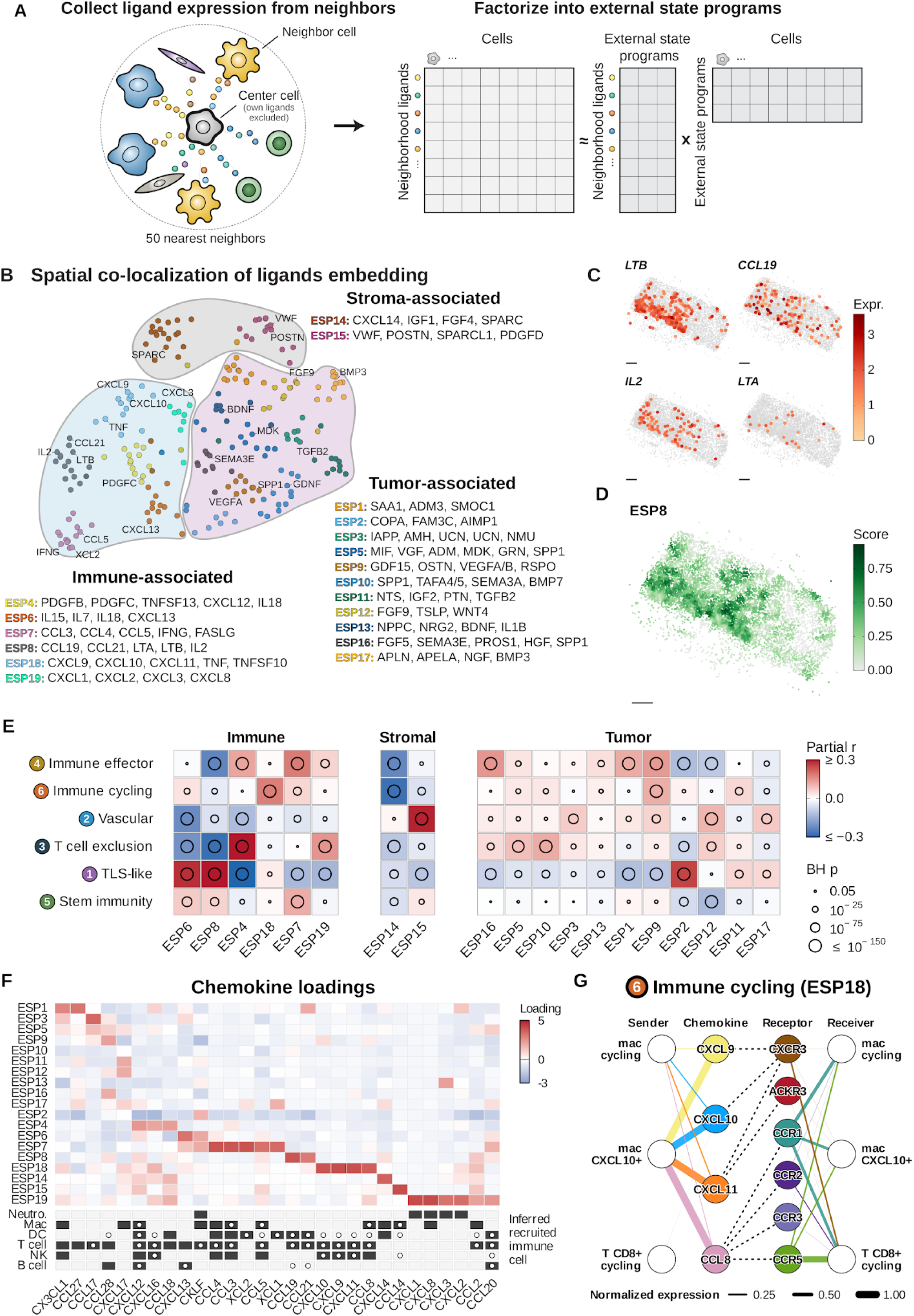
External state programs resolve spatially coordinated ligand environments in melanoma. (A) A schematic of external state program discovery. (B) UMAP of ligands embedded by their ESP loadings, colored by the program on which each ligand loads most strongly. Colored regions represent the grouping of ESPs into immune-, tumor-, and stroma-associated programs. (C) Spatial plot of log-normalized expression of four top-loading ESP8 ligands in the cells of sample s23. Cells with no detected expression are gray. Scale bars are 500 µm. (D) Spatial plot of ESP8 usage in each cell of sample s23. Usage is normalized to sum to 1 across the 19 ESPs in each cell. The scale bar is 500 µm. (E) Associations between immune hubs and ESPs. Tile color represents the partial correlation from linear models of hub score on ESP neighborhood usage across non-malignant cells, with sample as a fixed effect. Circle area represents −log10 Benjamini-Hochberg-adjusted p values. Programs are grouped into immune-, stroma-, and tumor-associated compartments. (F) Chemokine loadings from ESPs, z-scored across programs. Below the heatmap, dark tiles mark the immune cell types each chemokine is known to recruit, and white dots mark the cell types in which a cognate receptor is detected in our data. Neutro. stands for neutrophils, Mac for macrophages, and DC for dendritic cells. (G) Chemokine signaling within the immune cycling hub through ESP18, from sender cell types (left) through ESP18 chemokines and their receptors to receiver cell types (right). Senders and receivers are the cell types of the hub. Edge width is the mean expression of the chemokine in the sender cell type, or of the receptor in the receiver cell type, normalized across all cell types. Dotted lines show known ligand-receptor pairs.

We next examined the cellular origins, spatial organization, and functional composition of the 19 ESPs. Based on the relative contributions of different sender cell types, we grouped the programs into immune-associated, stroma-associated, and tumor-associated ESPs (Figure S5C). Malignant-associated programs generally cover more tissue area per sample than immune- and stroma-associated programs (Figure S5D). Most external state programs are expressed in multiple distinct spatial regions per sample, with an average of 3.7 ± 2.2 (mean ± standard deviation) distinct spatial regions per sample (Figure S5E), suggesting that similar ligand environments recur throughout a tumor. For 14 of the 19 ESPs, the cell types and states present in each neighborhood explained only part of the spatial variation in ESP usage (Figure S5F). ESPs therefore distinguish neighborhoods with similar cellular composition by the combinations of ligands their cells express.

Although ESPs were defined solely on the basis of spatial co-variation, their constituent ligands often shared related biological functions. For example, among the immune-associated ESPs, ESP18 consists of interferon-induced inflammatory chemokines (CXCL9, CXCL10, CXCL11), ESP7 consists of cytotoxic effector T and NK cell chemokines and cytokines (CCL3, CCL4, IFNG), and ESP19 consists of neutrophil-recruiting chemokines (CXCL1, CXCL2, CXCL8) (Figure S6). The stroma-associated external state programs include a fibroblast secretome ESP14 (IGF1, CXCL14) and a vascular ligand program, ESP15 (VWF, SPARCL1). Finally, the tumor-associated external state programs include ESP5 consisting of hypoxia and stress-response ligands (MIF, VGF, MDK), ESP3 consisting of neuroendocrine peptide-hormone ligands (IAPP, AMH, UCN2), and ESP9 consisting of angiogenic factors (GDF15, VEGFA, VEGFB), among others. Overall, ESPs capture distinct, spatially coordinated signaling environments associated with immune, stromal, and malignant cell functions, providing a framework to investigate how these signals shape the organization of immune hubs.

### External state program associations with immune hubs

We next asked whether distinct multicellular hubs were characterized by different combinations of ESPs. We quantified the association between each ESP and each hub using regression of each hub’s score on the usage of each ESP (Methods). Although four of the six hubs were enriched for lymphocytes, they were associated with markedly different signaling environments (Figure 2E).

The TLS-like hub was dominated by lymphoid tissue organizer ligands from ESP8 (CCL19, LTB, IL2; partial r = 0.48) and canonical immune cytokines from ESP6 (IL15, IL7, TNFSF10; partial r = 0.28). It was depleted of cytotoxic T and NK cell effector ESP7 (CCL3, CCL4, IFNG; partial r = −0.13) and the myeloid-stromal ESP4 (PDGFB, PDGFC; partial r = −0.39). The immune effector hub was most associated with the cytotoxic T and NK cell ESP7 (CCL3, CCL4, CCL5, IFNG; partial r = 0.18) and with tumor growth-factor and stress programs (ESP16, partial r = 0.15; ESP9, partial r = 0.14), while the immune cycling hub was marked by the interferon-induced chemokine ESP18 (CXCL9, CXCL10, CXCL11; partial r = 0.18). The stem-immunity hub shared features of both the TLS-like and immune effector signaling environments. Thus, spatially distinct lymphocyte-enriched hubs are characterized by different combinations of immune-associated ligand programs.

The T cell exclusion hub had the strongest positive association of any hub with ESP4 (PDGFC, PSAP, IL18; partial r = 0.35) together with the neutrophil-recruiting chemokine ESP19 (CXCL1, CXCL8; partial r = 0.15) and tumor-derived neurotrophic and hypoxia programs (ESP10, partial r = 0.12; ESP5, partial r = 0.09), and depletion of both lymphoid ESP8 and ESP6 (partial r = −0.28 and −0.21). The vascular hub tracked the endothelial ligand ESP15 (VWF, SPARCL1; partial r = 0.29). Therefore, lymphoid and myeloid-stromal ligand programs partition in opposite directions across hubs, with the T cell exclusion hub defined by a macrophage- and tumor-derived ligand environment and depletion of lymphoid cytokine programs.

Because chemokines govern immune cell recruitment, we examined which specific chemokine ligands and associated programs may contribute to the spatial architecture of immune hubs in melanoma. Of the 228 ligands in the ESP panel, 29 are chemokines, and they are distributed non-randomly across the 19 programs (χ² = 52.8, permutation p = 5×10⁻⁵), with enrichment of chemokines among the top-20 ligands of ESP19, ESP7, and ESP18 (respective Fisher’s exact test p = 1.6×10⁻⁴, 0.006, and 0.027; only ESP19 remained significant after Benjamini-Hochberg correction) (Figure 2F). Chemokines that share a receptor were 5.5-fold more likely to belong to the same ESP than expected by chance (50% versus 9%, permutation p < 1×10⁻⁴). For example, CXCR3 ligands (CXCL9, CXCL10, CXCL11) grouped into ESP18, CXCR2 ligands (CXCL1, CXCL2, CXCL3, CXCL8) into ESP19, CCR7 ligands (CCL19, CCL21) into ESP8, and XCR1 ligands (XCL1, XCL2) into ESP7. We next examined how these distinct chemokine programs were associated with immune hubs and their cellular organization. The immune cycling hub was enriched for ESP18 (CXCL9, CXCL10, CXCL11, CCL8), with CXCL10+ macrophages contributing the majority of local chemokine expression and potentially promoting the recruitment of additional macrophages and CD8 T cells (Figure 2G). The immune effector hub was associated with ESP7 chemokines (CCL3, CCL4, XCL2, CCL5, XCL1), which may promote T and NK cell recruitment. In the stem-immunity hub, ESP8 chemokines (CCL19, CCL21), expressed by fibroblasts, together with ESP7 chemokines, may contribute to the organization of stem-like tumor-reactive CD8 T cells (Figure S7). The T cell exclusion hub was associated with ESP4 chemokines (CXCL12, CXCL16, CCL18). Although neutrophils are poorly captured by single-nucleus RNA-seq, the enrichment of the neutrophil-recruiting chemokine program ESP19 in the T cell exclusion hub suggests that neutrophils may also accumulate in these regions (Figure 2E-F). Together, these findings show that distinct immune hubs are associated with coordinated ligand signaling environments that may contribute to their cellular composition and spatial organization, providing a framework to understand how local signaling relates to the states of individual immune cells.

### Hubs and ligand environments of tumor-reactive versus bystander CD8 T cells

Having defined fine-grained cell states, recurrent spatial hubs and their external state programs, we next used the Slide-tags data to examine key cell populations in the melanoma microenvironment, beginning with T cells, followed by macrophages, fibroblasts, and malignant cells in subsequent sections. We first associated external state programs with each T and NK cell state and noticed strong differences in the local ligand environments between CD4 and CD8 T cell populations, as well as substantial heterogeneity within each compartment (Figure S8A). Given this heterogeneity, we asked whether tumor-reactive and bystander CD8 T cells occupy distinct spatial niches and ligand signaling environments. We separated CD8 T cells into tumor-reactive and bystander populations using CXCL13 expression, which is a strong marker of precursor and terminally differentiated tumor-reactive CD8 T cells^23^. The putative tumor-reactive CD8 T cells in our dataset comprised stem-like PD1+CXCL13+TCF7+ T cells, non-stem-like PD1+CXCL13+TCF7- T cells, and cycling CD8 T cells (Figure S8B). The other four states were classified as bystander CD8 T cells. Relative to bystander CD8 T cells, tumor-reactive CD8 T cells were enriched in immune effector hubs and stem-immunity hubs, whereas bystander CD8 T cells were enriched in TLS-like hubs (Figure 3A). Although the T cell exclusion hub was generally depleted of T cells, the CD8 T cells present in the hub were more often tumor-reactive than bystander.

**Figure 3.**
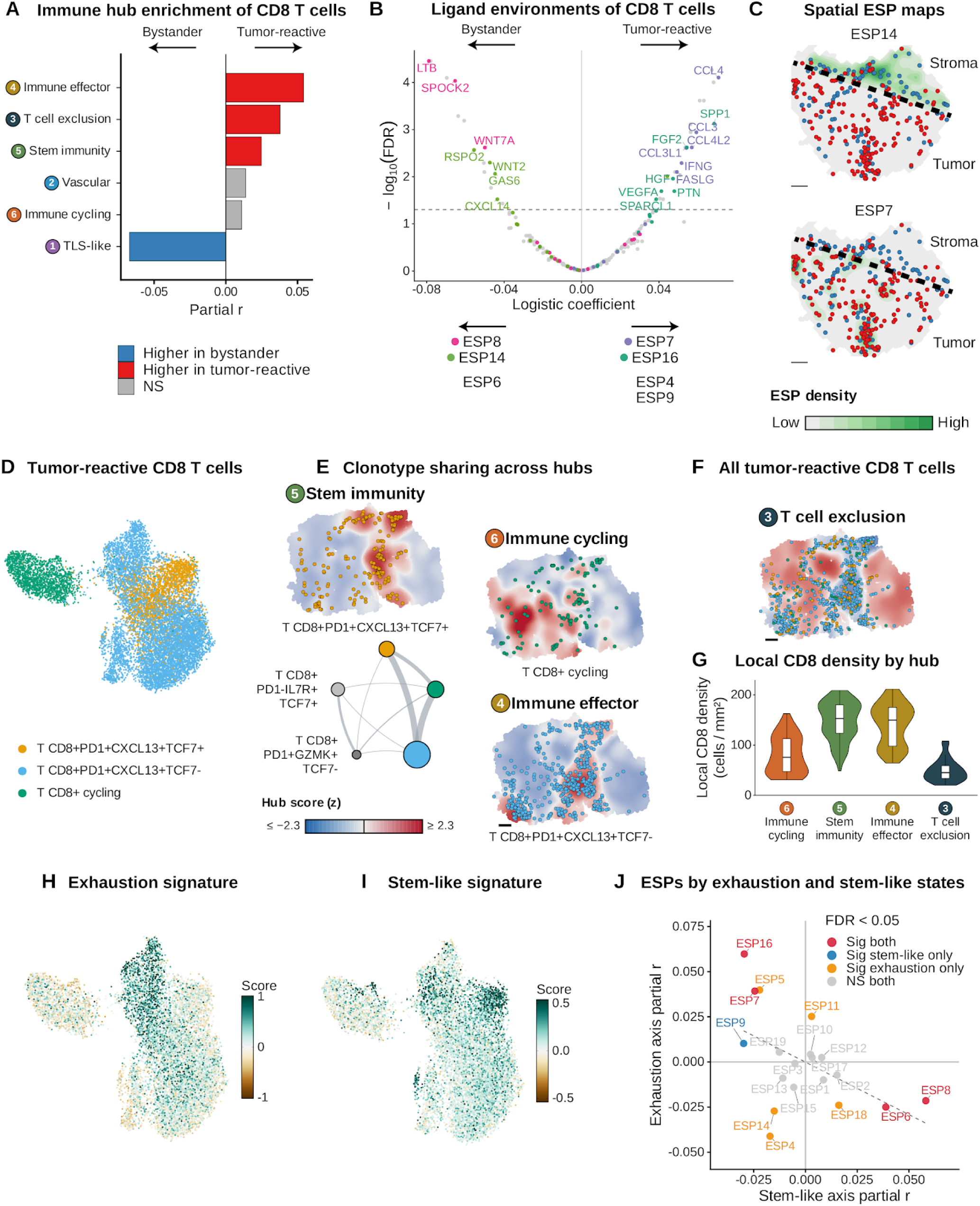
Tumor-reactive CD8 T cells occupy distinct ligand environments and share clonotypes across immune hubs. (A) Immune hub enrichment of tumor-reactive versus bystander CD8 T cells. Bars show the partial correlation of each hub score with T cell group across CD8 T cells, with sample as a fixed effect. Gray bars (NS) are not significant (Benjamini-Hochberg FDR > 0.05). (B) Neighborhood ligands associated with tumor-reactive versus bystander CD8 T cells. Points show coefficients from logistic regressions of T cell group on each ligand’s neighborhood expression across CD8 T cells, with sample as a fixed effect. Top-loading ligands of ESP7, ESP8, ESP14, and ESP16 are colored by program. ESPs listed below each arrow are significantly associated with that T cell group in the same test applied to ESP usage (Benjamini-Hochberg FDR < 0.05). ESP6, ESP4, and ESP9 are significant but are not shown as colors. The dashed line marks a Benjamini-Hochberg FDR of 0.05. (C) Spatial maps of ESP14 (top) and ESP7 (bottom) usage density in sample s19, with tumor-reactive (red) and bystander (blue) CD8 T cells overlaid. The dashed line represents the approximate boundary between stroma and tumor in this sample. Scale bars are 500 µm. (D) UMAP of tumor-reactive CD8 T cells, colored by state. (E) Clonotype sharing between CD8 T cell states in the TCR-sequenced sample s16. In the network, nodes are CD8 T cell states, sized by the number of cells with a recovered TRB chain, and edge width is the number of expanded clonotypes shared between two states. The maps show hub scores in s16, with the CD8 T cells of the state matched to each hub overlaid. Hub scores are z-scores of each hub’s enrichment around a cell relative to the sample’s cell type composition, smoothed over neighboring cells as in Figure 1C. The three maps share one color scale. The scale bar is 500 µm. (F) T cell exclusion hub score in s16, scored and colored as in (E), with all tumor-reactive CD8 T cells overlaid and colored by state as in (D). The scale bar is 500 µm. (G) Local CD8 T cell density around TRB+ CD8 T cells in s16, by the hub each cell occupies. Boxes show the median and interquartile range. (H, I) Exhaustion (H) and stem-like (I) scores of tumor-reactive CD8 T cells on the UMAP from (D). (J) ESPs associated with exhaustion and stem-like signatures. Partial correlation of each ESP’s neighborhood usage with the stem-like score (x axis) and the exhaustion score (y axis) across tumor-reactive CD8 T cells, with sample as a fixed effect. Points are colored by significance on each axis (Benjamini-Hochberg FDR < 0.05). The dashed line is a linear fit.

We next asked which local ligand programs distinguished the environments of tumor-reactive and bystander CD8 T cells (Figure 3B, Methods). ESPs resolved the mixed ligand environments surrounding tumor-reactive CD8 T cells into distinct programs associated with T cell activation and recruitment, including ESP7 (CCL3, CCL4, IFNG), and immune suppression, including tumor-associated ESP16 (SPP1, PTN, FGF2) and ESP9 (GDF15, VEGFA). In contrast, bystander CD8 T cells were enriched for lymphoid tissue organizer ligands such as LTB from ESP8, lymphoid homeostatic cytokines from ESP6, and fibroblast secretome ligands from ESP14 (WNT2, RSPO2). Spatially, we observed bystander CD8 T cells to be enriched in tumor-adjacent ligand environments, while tumor-reactive CD8 T cells were infiltrated into the tumor and existed in clusters of CD8 T cells surrounded by ligands from ESP7 (CCL3, CCL4, IFNG) (Figure 3C). Thus, tumor-reactive CD8 T cells encounter a combination of immune-activating and potentially suppressive ligand programs within the tumor, whereas bystander CD8 T cells preferentially occupy environments enriched for lymphoid organization and homeostatic signals. ESPs can therefore separate the mixed ligand environment around a cell into distinct signaling functions that may shape its state.

### Clonotype sharing in tumor-reactive CD8 T cells across immune hubs

Tumor-reactive CD8 T cells occupied several transcriptional states and spatial hubs, raising the question of whether these populations represent distinct T cell clones or whether individual clones occupy multiple cellular states and environments. To examine the clonal relationships among these states, we performed targeted T cell receptor enrichment on a T cell-rich melanoma sample (s16). Analysis of T cell receptor beta-chain sequences revealed that tumor-reactive CD8 T cells belonging to the same clonotype spanned cycling, TCF7+ stem-like, and TCF7- states within the same tumor (Figure 3D-E). Of 45 expanded clonotypes, 32 spanned more than one state, but only 5 were shared between tumor-reactive and bystander CD8 T cells. Single tumor-reactive clonotypes included TCF7+, TCF7-, and cycling cells located across the stem-immunity, immune cycling, and immune effector hubs of the same tumor region (Figure S8C). Cells belonging to the same clonotype clustered spatially (z = -2.9, p = 0.003), consistent with local expansion or recruitment to antigen-specific regions (Figure S8D). The fraction of CD8 T cells belonging to an expanded clonotype was highest in the immune cycling hub (61%, 25/41) and lowest in the T cell exclusion hub (44%, 12/27), although these differences were not statistically significant in this single section (χ^2^ test across hubs, p = 0.60) (Figure S8E). The T cell exclusion hub also had the lowest local CD8 T cell density (median 45 cells/mm^2^ vs 150-153 cells/mm^2^ in the immune effector and stem-immunity hubs; Kruskal-Wallis p = 7×10^-22^) (Figure 3F-G). Clonally related tumor-reactive CD8 T cells thus occupied distinct transcriptional states across multiple immune hubs within the same tumor, while the T cell exclusion hub contained few CD8 T cells and the lowest proportion belonging to expanded clonotypes. This pattern suggests that the exclusion hub may be less permissive to T cell recruitment, local expansion, or persistence.

### External state programs during the lifecycle of tumor-reactive CD8 T cells

We next asked whether exhaustion and loss of stem-like properties in tumor-reactive CD8 T cells were associated with distinct ESPs. We scored each cell along these two transcriptional axes^2,24^ and identified their associated ESPs (Figure 3H-J). Several programs distinguished the two axes. ESP5 (SPP1, MDK, GRN) and ESP11 (NTS, PTN, TGFB2) were associated with greater exhaustion without a significant association with stem-like state, whereas the angiogenic factor-enriched ESP9 (GDF15, OSTN, VEGFA) was associated with loss of stem-like properties but not exhaustion. Other ligand environments were shared across both axes. Tumor-associated ESP16 (SPP1, PROS1, SEMA3E) and immune-associated ESP7 (CCL3, CCL4, IFNG) were associated with greater exhaustion and loss of stem-like properties. The ESP7 association may reflect the activated, differentiated environment occupied by tumor-reactive CD8 T cells. Conversely, lymphoid-associated ESP8 (CCL19, LTB, IL2) and ESP6 (IL15, IL7, IL18) were associated with lower exhaustion and retention of stem-like properties, consistent with prior evidence that IL-15 promotes self-renewal of progenitor exhausted CD8 T cells^25^. Together, these findings suggest that exhaustion and loss of stem-like properties are associated with overlapping but distinct components of the local ligand environment.

At the tissue level, the T cell exclusion hub was depleted of ESP6 and ESP8, the programs associated with lower exhaustion and retention of stem-like properties, and enriched for the exhaustion-associated ESP5. In addition to these ligand programs, the exclusion hub was enriched for the macrophage-derived ESP4. Within regions containing malignant cells, SPP1+ macrophage density was negatively associated with tumor-reactive CD8 T cell density (partial r = -0.23, FDR < 10^-100^), whereas SIGLEC10+ macrophages showed a positive association (partial r = 0.12, FDR < 10^-100^) (Figure S8F). These observations led us to hypothesize that distinct macrophage states shape local ligand environments and cellular neighborhoods that support or restrict T cell accumulation and antitumor activity.

### Macrophages are central players across melanoma immune hubs

Given the contrasting spatial associations between macrophage states and tumor-reactive CD8 T cells, we next examined variation in macrophage state across melanoma immune hubs. We identified eight macrophage states in our Slide-tags data, with each population exhibiting distinct spatial organizations. Most notably, four noncycling macrophage states were central members of three of these hubs: CXCL10+ macrophages in the immune cycling hub, SIGLEC10+ macrophages in the immune effector hub, and SPP1+ and GPNMB+ macrophages in the T cell exclusion hub. Scoring these macrophages for all four state signatures showed that the states form a continuum, with individual cells co-expressing signatures to varying degrees (Figure 4A). The continuum ran between two poles. CXCL10+ and SIGLEC10+ macrophages occupied the interferon-responsive, immune-activated end of this continuum, while SPP1+ and GPNMB+ macrophages occupied the end characterized by tissue-remodeling and lipid-processing programs, consistent with the CXCL9:SPP1 macrophage polarity described across human cancers^26^. The remaining four states comprised FCN1+ monocyte-like macrophages, F13A1+ tissue-resident-like macrophages, MMP12+ matrix-remodeling and antigen-presenting macrophages, and cycling macrophage populations. Thus, macrophage states spanning a continuous spectrum of immune activation and tissue remodeling were differentially organized across lymphocyte-rich and T cell exclusion hubs.

**Figure 4.**
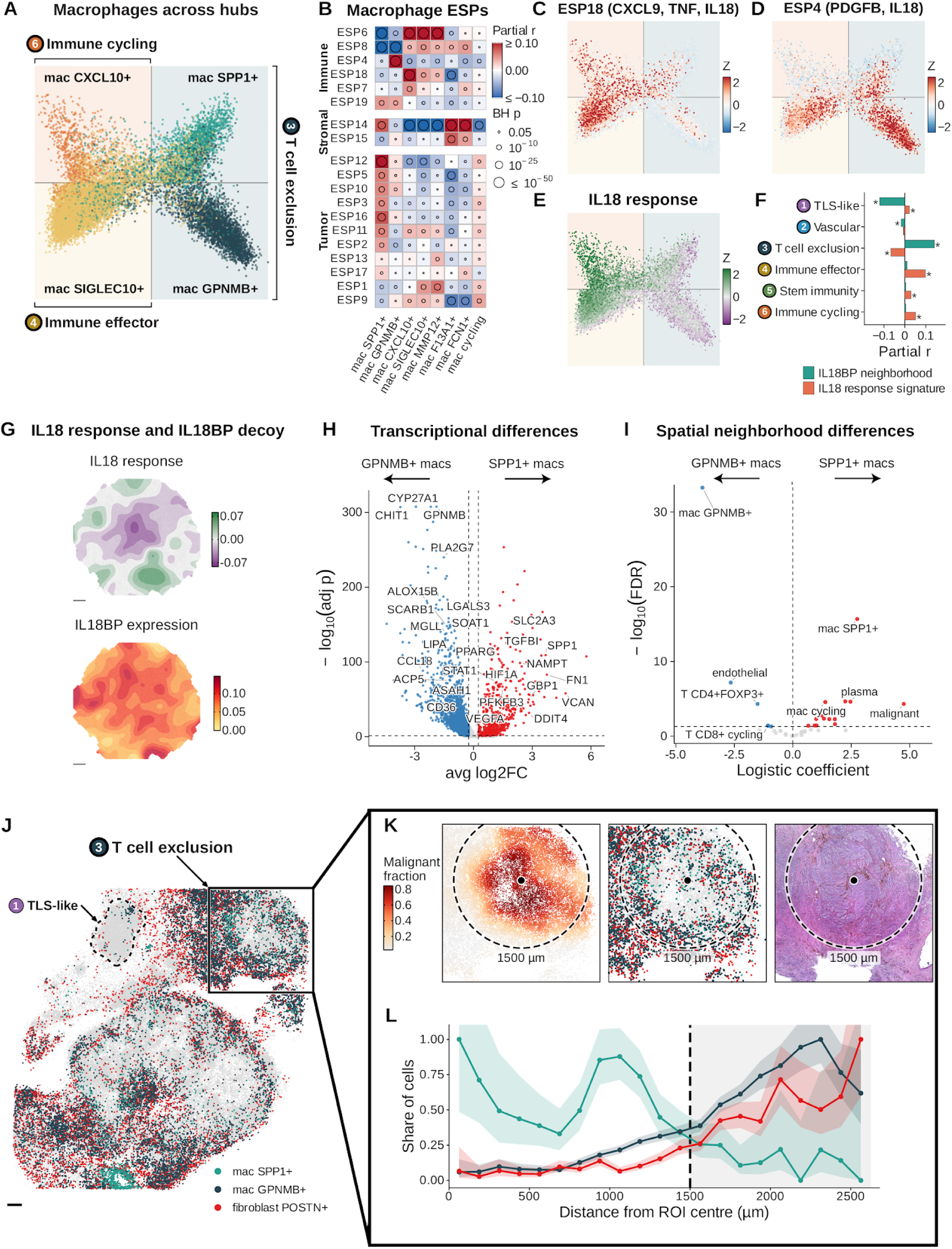
Distinct macrophage states characterize lymphocyte-rich and T cell exclusion hubs in melanoma. (A) Butterfly plot of four macrophage state signatures, in which each point is a macrophage of one of the four states. The vertical axis contrasts the SPP1/CXCL10 pair with the GPNMB/SIGLEC10 pair, and the horizontal axis the two states within each pair. Cells are colored by state. Brackets mark the hub in which each state is enriched. (B) Associations between macrophage state signatures and ESP neighborhood usage across macrophages. Tile color represents the partial correlation, with sample as a fixed effect. Circle area represents the −log10 Benjamini-Hochberg-adjusted p value. (C and D) Neighborhood usage of ESP18 (C) and ESP4 (D) on the butterfly plot from (A), z-scored across the macrophages shown. (E) Macrophage IL18 response signature on the plot from (D) z-scored across macrophages. (F) Partial correlation of the IL18 response signature (orange) and neighborhood IL18BP (teal) with each hub score across macrophages, with sample as a fixed effect. Asterisks mark Benjamini-Hochberg FDR < 0.05. (G) IL18 response signature of macrophages (top) and IL18BP expression in all cells (bottom) in sample s15, each smoothed over neighboring cells. Scale bars are 500 µm. (H) Differential expression between SPP1+ and GPNMB+ macrophages. Colored genes have Bonferroni-adjusted p < 0.05 and |log2 fold change| ≥ 0.25. (I) Local cell type density around SPP1+ versus GPNMB+ macrophages. Points show coefficients from logistic regressions of macrophage state on each cell type’s local density, with sample as a fixed effect. Positive values indicate higher density around SPP1+ macrophages. The dashed line marks a Benjamini-Hochberg FDR of 0.05. (J) T cell exclusion hub members in the FFPE Slide-tags sample s32. The dashed outline marks a tertiary lymphoid structure and the box marks the region shown in (K). The scale bar is 500 µm. (K) Region boxed in (J), showing the local malignant cell fraction (left), hub members (middle), and the registered H&E section (right). The dashed circle is 1,500 µm from the region center. (L) Fraction of cells belonging to each hub member state in concentric rings around the center in (K), scaled to each state’s maximum. Shading shows the 95% confidence interval. The dashed line marks 1,500 µm, and rings in the gray region are truncated by the region boundary.

Although CXCL10+ and SIGLEC10+ macrophages occupied the immune-activated end of the macrophage continuum, they were preferentially associated with different ESPs. Both populations occupied ligand environments enriched for immune cytokine programs, including ESP6 (IL7, IL15) and ESP18 (CXCL9, TNF) (Figure 4B). CXCL10+ macrophages additionally correlated with ESP7 (CCL3, IFNG). CXCL10+ and SIGLEC10+ macrophages were similar in transcriptional state despite their different spatial organization. CXCL10+ macrophages expressed a stronger interferon-stimulated gene program, while SIGLEC10+ macrophages expressed MERTK, a phagocytic receptor associated with efferocytosis and suppression of type I interferon signaling (Figure S9A)^27^.

Given the differences in interferon-stimulated genes between CXCL10+ and SIGLEC10+ macrophages, we asked more generally which cytokine responses distinguished macrophage populations. We took response signatures from our previous immune cytokine dictionary and scored macrophages against each tested cytokine^28^. While SIGLEC10+ macrophages showed more evidence of IFNγ response than SPP1+ and GPNMB+ macrophages, CXCL10+ macrophages were the top responders to IFNγ and most other cytokines (Figure S9B). We therefore interpret CXCL10+ macrophages as an immune-activated population that may recruit T and NK cells and support their expansion, while the SIGLEC10+ population may reflect macrophages clearing apoptotic material generated by cytotoxic lymphocytes in nearby immune effector hubs.

### IL18BP is associated with attenuated IL18 signaling in the T cell exclusion hub

In contrast to CXCL10+ and SIGLEC10+ macrophages, SPP1+ and GPNMB+ macrophages showed weaker response signatures for activating cytokines such as IFNγ and were associated with tumor-associated ESPs (SPP1+ macrophages) or with the myeloid ESP4 (GPNMB+ macrophages). Interestingly, two IL18-containing external state programs spanned opposite sides of the macrophage state spectrum. CXCL10+ and SIGLEC10+ macrophages were enriched for ESP18 (CXCL9, TNF, IL18), while GPNMB+ macrophages were enriched for ESP4 (PDGFB, PDGFC, IL18) (Figure 4C-D). Despite the presence of IL18 in both ligand environments, ESP18 was more strongly associated with the experimentally defined IL18 response signature than ESP4 (Figure 4C-E). Consistent with this observation, macrophages in the immune effector, immune cycling, stem-immunity, and TLS-like hubs were positively correlated with the IL18 response signature, while macrophages in the T cell exclusion hub were negatively correlated with IL18 response (Figure 4F).

The discordance between local IL18 expression and macrophage IL18 response within the T cell exclusion hub prompted us to investigate potential negative regulators of IL18 signaling. We examined IL18BP, a decoy receptor that binds IL18 in the extracellular space and reduces anti-tumor immunity^29^. Across macrophages, neighborhood IL18BP levels correlated most strongly with the T cell exclusion hub score (partial r = 0.14, BH p = 2.8×10^-85^), and IL18 response scores were highest in IL18BP-low regions of the tumor (Figure 4F-G). IL18BP was expressed primarily by malignant cells, with an additional contribution from macrophages (Figure S9C). These observations suggest that local IL18BP production may limit macrophage responses to IL18 within the T cell exclusion hub, potentially dampening antitumor immunity despite the presence of IL18-containing ESPs.

### Two transcriptionally and spatially distinct macrophage states within the T cell exclusion hub

Having characterized the signaling environment of the T cell exclusion hub, we next examined how its SPP1+ and GPNMB+ macrophages differed in their transcriptional programs. Previous spatial profiling studies across tumor types have described tumor-associated macrophages co-localizing with cancer-associated fibroblasts in generally immune-cold regions^12–16^, but limited transcriptional resolution has often constrained characterization of the macrophage states within these niches. We used the transcriptomic depth of Slide-tags to compare these two macrophage states within the niche they shared with POSTN+ fibroblasts. SPP1+ macrophages expressed SPP1, which encodes osteopontin, a secreted matrix-associated protein that regulates cell adhesion and migration through integrin and CD44 signaling^30^. SPP1 has been implicated in stromal remodeling and suppression of CD8 T cell activation and effector function^31,32^. These macrophages also expressed FN1, VCAN, and hypoxia-associated genes including HIF1A, VEGFA, DDIT4, and SLC2A3. GPNMB+ macrophages expressed GPNMB, a transmembrane glycoprotein implicated in the clearance of cellular debris and tissue repair^33^, alongside a lipid-processing program marked by CYP27A1, PPARG, LGALS3, IGF1R, LIPA, and PLA2G7 (Figure 4H). Thus, although both states occupied the less inflammatory, tissue-remodeling pole of the macrophage continuum (Figure 4A), they differed in their usage of key hypoxia-associated and lipid-processing programs.

Given their distinct transcriptional programs, we asked whether SPP1+ and GPNMB+ macrophages occupied different spatial environments within the T cell exclusion hub. SPP1+ macrophages were preferentially associated with malignant cells, whereas GPNMB+ macrophages were more strongly associated with regulatory T cells, endothelial cells, and POSTN+ fibroblasts (Figure 4I). This spatial organization was particularly apparent in FFPE Slide-tags data, where SPP1+ macrophages were positioned deep within malignant-cell-dense regions, while GPNMB+ macrophages occupied tumor-adjacent, POSTN-rich stromal regions closer to the tumor edges (Figure 4J-L, Figure S9D). In the same section, a TLS-like hub contained few macrophages of either state, indicating that their accumulation varied across immune neighborhoods within a single tumor (Figure 4J). Visium HD data supported the co-localization of GPNMB+ macrophages with POSTN+ fibroblasts and the closer proximity of SPP1+ macrophages than GPNMB+ macrophages to malignant cells (median distance to nearest malignant cell 13.5 vs 211 µm, Wilcoxon p < 10^-300^) (Figure S9E-F). The hypoxia-associated program of SPP1+ macrophages was consistent with adaptation to local stress within densely packed malignant regions. By contrast, the lipid-processing features of GPNMB+ macrophages, together with their proximity to endothelial cells, regulatory T cells, and fibroblasts at tumor edges, suggested a role in tissue remodeling and repair. These findings resolve two transcriptionally distinct and spatially organized macrophage states within the shared macrophage-fibroblast niche, suggesting complementary functions within the malignant compartment and surrounding stroma.

### External state programs of stromal cells

The spatial association of SPP1+ and GPNMB+ macrophages with POSTN+ fibroblasts raised the question of which local signals might contribute to the fibroblast state within the T cell exclusion hub. We therefore examined the ESPs associated with fibroblast and vascular cell populations across melanoma immune hubs. Endothelial cells and pericytes were enriched for the angiogenesis-associated ESP9 (GDF15, VEGFA, VEGFB), with endothelial cells additionally associated with stroma-associated ESP15 (VWF, SPARCL1) and inflammatory cytokine ESP18 (CXCL9, CXCL10, TNF) (Figure 5A). Fibroblast ligand environments varied with their spatial niches. CCL19+ fibroblasts in the stem-immunity hub were enriched for immune cytokine programs ESP6 (IL15, IL7, TNFSF10) and ESP8 (CCL19, LTB, IL2). NR1H4+ fibroblasts in TLS-like hubs shared enrichment for ESP8, alongside tumor-associated ESP12 (FGF9, TSLP, WNT4) and ESP17 (APLN, APELA, NGF). By contrast, CXCL14+ fibroblasts were enriched only for stroma-associated ESPs and depleted of most tumor-associated programs, consistent with their location outside the tumor bed. POSTN+ fibroblasts in the T cell exclusion hub occupied a different ligand environment, enriched for myeloid ESP4 (PDGFC, PSAP, IL18), neutrophil chemokine-rich ESP19 (CXCL1, CXCL2, CXCL8), and several tumor-associated programs. These included the SPP1-containing programs ESP5 (MDK, GRN, SPP1) and ESP10 (SPP1, TAFA4, SEMA3A). The enrichment of myeloid ESP4 and tumor-associated ESP5 around POSTN+ fibroblasts nominated ligands from both programs as candidate regulators of this fibroblast state (Figure 5B).

**Figure 5.**
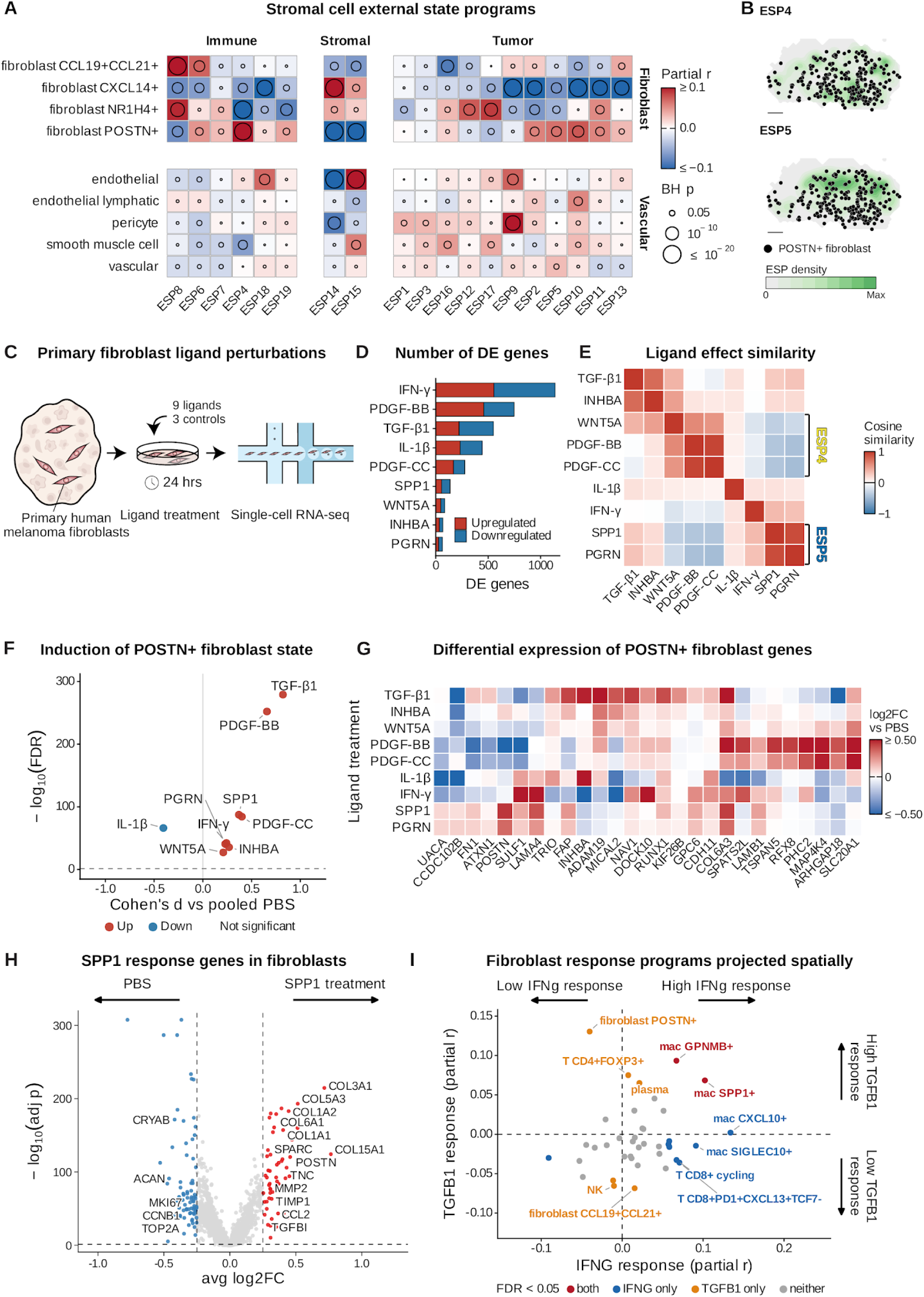
Ligand perturbation of primary melanoma fibroblasts identifies drivers of the POSTN+ state. (A) Associations between stromal cell states and ESPs across stromal cells. Tile color represents the partial correlation from one-versus-rest linear models of state on ESP neighborhood usage, with sample as a fixed effect. Circle area represents the −log10 Benjamini-Hochberg-adjusted p value. (B) Spatial maps of ESP4 (top) and ESP5 (bottom) usage density in sample s18, with POSTN+ fibroblasts overlaid in black. Scale bars are 500 µm. (C) Primary melanoma-derived fibroblasts were profiled by single-cell RNA-seq after 24 h of treatment with one of nine recombinant ligands or PBS. (D) Number of genes up- or down-regulated in fibroblasts by each ligand relative to PBS (Benjamini-Hochberg FDR < 0.05 and |log2 fold change| ≥ 0.25). (E) Cosine similarity of log2 fold changes between ligand treatments. Brackets mark ligands that load on ESP4 or ESP5. (F) Induction of the POSTN+ fibroblast signature by each ligand. Each point is one ligand, with Cohen’s d relative to PBS on the x axis and the −log10 FDR of a Wilcoxon rank-sum test on the y axis. The dashed line marks an FDR of 0.05. (G) Log2 fold change relative to PBS of POSTN+ fibroblast signature genes changed by at least one ligand. Ligands are ordered as in (E). (H) Differential expression between SPP1- and PBS-treated fibroblasts. Colored genes have Benjamini-Hochberg FDR < 0.05 and |log2 fold change| ≥ 0.25 (dashed lines). (I) Cell type densities associated with IFN-γ and TGF-β1 response scores in POSTN+ fibroblasts of the Slide-tags cohort. Points show the partial correlation of each response score with each cell type’s local density, with sample as a fixed effect. Points are colored by significance on each axis (Benjamini-Hochberg FDR < 0.05).

### Ligand response signatures in primary human melanoma fibroblasts

We next asked whether ligands from ESP4 and ESP5 could induce components of the POSTN+ fibroblast state. We selected WNT5A, PDGF-BB, and PDGF-CC from ESP4 and SPP1 and GRN from ESP5, linking the perturbations to the ligand environments observed around POSTN+ fibroblasts in tissue. We also included TGFB1 as a known inducer of myofibroblast differentiation, IL1B and IFNγ to capture inflammatory and interferon-stimulated responses, and INHBA from the fibroblast secretome ESP14. We treated primary human fibroblasts isolated from a melanoma patient with these nine ligands for 24 hours before performing single-cell RNA-sequencing to define context-matched ligand response signatures (Figure 5C, Figure S10A-B).

The individual ligands produced transcriptional responses of different magnitudes. IFNγ, PDGF-BB, TGFB1, and IL1B each altered the expression of more than 400 genes relative to PBS controls (Figure 5D). IFNγ increased expression of interferon-response genes, including STAT1, IRF1, and CXCL9, whereas TGFB1 induced TGFBI and SERPINE1 alongside matrix-associated genes such as COL7A1 and COL5A1 (Figure S10C-D). PDGF-CC and SPP1 induced more than 100 differentially expressed genes, while WNT5A, INHBA, and GRN treatment resulted in smaller responses of 50-100 genes.

Despite these differences in magnitude, clustering by transcriptional response grouped ligands according to their ESP membership. SPP1 and GRN clustered together, as did WNT5A, PDGF-BB, and PDGF-CC. Thus, ligands grouped solely on the basis of their spatial co-variation in melanoma tissue elicited related transcriptional responses in primary melanoma-derived fibroblasts (Figure 5E).

We then asked which ligand responses reproduced the POSTN+ fibroblast state observed in melanoma tissue. POSTN encodes periostin, a secreted extracellular matrix protein, and marks a myofibroblastic cancer-associated fibroblast state associated with matrix remodeling and restricted T cell infiltration and function in several tumor types^34,35^. We therefore compared each ligand response with the full POSTN+ fibroblast signature defined in our Slide-tags data. TGFB1 was the strongest inducer of this signature, followed by PDGF-BB, PDGF-CC, and SPP1 (Figure 5F). These ligands induced different components of the POSTN+ fibroblast program (Figure 5G). TGFB1 increased expression of fibroblast activation genes, including FAP, RUNX1, and ADAM19, as well as INHBA, suggesting a possible autocrine signal that could reinforce activation. PDGF-BB and PDGF-CC preferentially induced genes involved in extracellular matrix organization and cytoskeletal regulation, including MAP4K4 and ARHGAP18. Unlike TGFB1 or PDGF-BB/CC, SPP1 and GRN increased POSTN itself, alongside LAMA4. SPP1 additionally induced extracellular matrix and matrix-remodeling genes, including COL3A1, COL5A3, COL1A2, COL1A1, SPARC, MMP2, and TNC (Figure 5H). This response suggests a route through which SPP1 could promote stromal changes that restrict T cell infiltration. SPP1 also increased expression of the macrophage chemokine CCL2, raising the possibility that fibroblast responses reinforce macrophage accumulation within the exclusion hub.

Having identified how individual ligands from different ESPs contributed to distinct components of the POSTN+ fibroblast program, we used the resulting response signatures to examine signaling environments in tissue. We asked whether POSTN+ fibroblasts with stronger IFNγ or TGFB1 responses occupied different cellular neighborhoods, linking our experimentally defined transcriptomic responses to the organization of the surrounding niche. POSTN+ fibroblasts with higher IFNγ response scores co-localized with members of the immune effector and immune cycling hubs, including tumor-reactive CD8 T cells and CXCL10+ macrophages (Figure 5I). Those with higher TGFB1 response scores co-localized with other POSTN+ fibroblasts, regulatory CD4 T cells, and plasma cells. Although SPP1+ and GPNMB+ macrophages were enriched in T cell exclusion hubs, both were associated with POSTN+ fibroblasts exhibiting higher IFNγ response scores as well as those with higher TGFB1 response scores. Their proximity to IFNγ-responsive fibroblasts suggests that these macrophage states also occupy neighborhoods with evidence of inflammatory signaling. Combined with the matrix-remodeling response induced by SPP1, this finding raises the possibility that exclusion-associated macrophages contribute to stromal remodeling in regions where inflammatory responses persist.

### Malignant cell internal state programs

Our analyses of immune and stromal cell states identified malignant cells as important contributors to the ligand environments associated with T cell dysfunction and fibroblast remodeling. We next asked whether distinct malignant cell states were differentially associated with these immune and stromal environments. Melanoma cells span a de-differentiation continuum from melanocytic-like to neural crest-like and undifferentiated states^1,36,37^. To resolve variation within these broad states, we applied Hotspot to malignant cells from the fresh-frozen Slide-tags data and identified 18 transcriptional programs (Figure 6A). Two captured functional states, an interferon-response program, m17 (module genes: STAT1, CXCL10), and a cell cycle program, m7 (MKI67, TOP2A). The remaining 16 comprised six melanocytic programs, including m13 (PMEL, TYRP1) and m18 (DCT, PAX3); seven transitory neural crest programs, including m5 (CDH19, SOX5) and m12 (GREB1, CTNNA2); and three undifferentiated programs, including m2 (ZEB1, VCAM1) and m10 (TGFB2, TNC). These annotations agreed with established melanoma differentiation signatures^36^ (Figure S11A). We refer to the melanocytic, transitory neural crest, and undifferentiated groups as malignant identity classes, reflecting broad differentiation states within which cells can vary in interferon response and proliferative activity. Each sample with malignant cells contained cells from at least two identity classes, and most contained all three (Figure S11B). Examining co-variation among malignant programs, we found that interferon-response program m17 co-varied with three of the six melanocytic programs and with the transitory neural crest programs m12 and m16 (Figure S11C). Cell cycle program m7 co-varied with one melanocytic program and two transitory neural crest programs but was not as clearly class-enriched as m17 usage. The identification of these programs allowed us to examine how both malignant cell identity and functional state varied with the surrounding environment.

**Figure 6.**
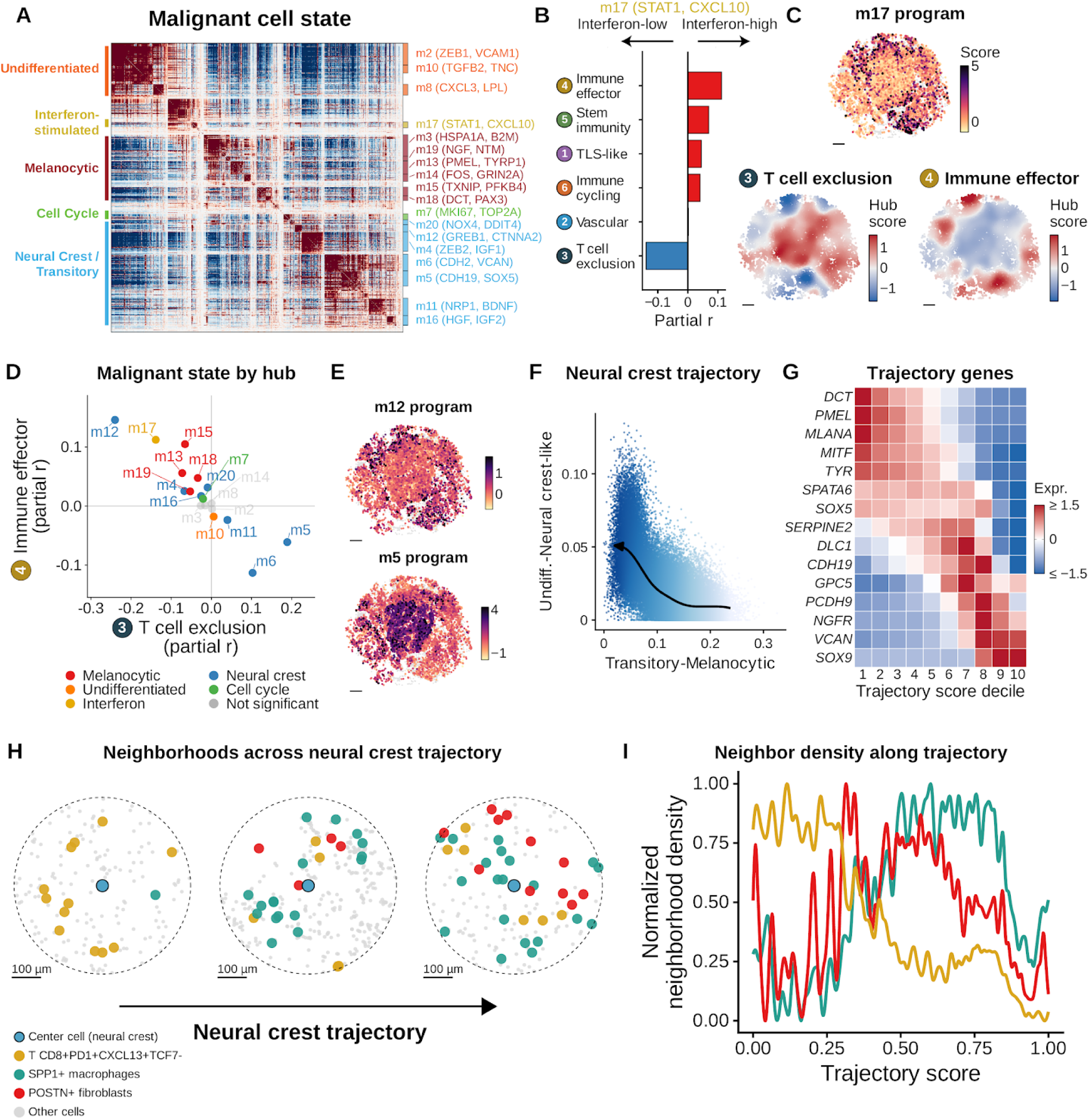
A neural crest de-differentiation trajectory is associated with T cell exclusion. (A) Malignant cell gene programs identified with Hotspot. Color shows the local correlation z-score between genes. Programs (numbered from m1 to m21, excluding three ambient modules) are labeled with two representative genes and grouped into classes. (B) Partial correlation of the m17 interferon program score with the local density of each hub across malignant cells, with sample as a fixed effect. Gray bars are not significant (Benjamini-Hochberg FDR > 0.05). (C) Malignant cells colored by m17 score (top) and T cell exclusion and immune effector hub scores (bottom) in sample s15. Scale bars are 500 µm. (D) Partial correlation of each malignant program with T cell exclusion hub density (x axis) and immune effector hub density (y axis), as in (B). Points are colored by program class, and gray points are not significant on either axis. (E) Spatial maps of the m12 (top) and m5 (bottom) program scores in malignant cells of sample s15. Scale bars are 500 µm. (F) Neural crest/transitory malignant cells scored for the Tsoi et al. transitory–melanocytic (x axis) and undifferentiated–neural crest-like (y axis) signatures. Each cell’s projected position on the fitted curve defines its trajectory score, from 0 (more melanocytic) to 1 (more undifferentiated). (G) Mean expression of melanocytic and neural crest genes in neural crest/transitory malignant cells across trajectory score deciles, z-scored across deciles. (H) Neighborhoods (300 µm, dashed circle) of three neural crest/transitory malignant cells from one patient with increasing trajectory score. The center cell is blue, and CXCL13+ CD8 T cells, SPP1+ macrophages, and POSTN+ fibroblasts are colored. Scale bars are 100 µm. (I) Fraction of CXCL13+ CD8 T cells, SPP1+ macrophages, and POSTN+ fibroblasts within 300 µm of each neural crest/transitory malignant cell whose highest-scoring program is m5, m6, m11, or m12, along the trajectory score, smoothed and scaled per cell type.

### Malignant cell functional states across immune hubs

We began with the interferon-response and cell-cycle programs to ask how malignant cell inflammatory responses and proliferative activity related to local immune organization. Malignant cells expressing higher levels of the interferon-response program were preferentially associated with immune effector, stem-immunity, TLS-like, and immune cycling hubs (partial r = 0.11, 0.07, 0.05, 0.04), whereas interferon-low cells were more commonly found near T cell exclusion hubs (partial r = -0.14; all FDR < 10^-38^) (Figure 6B-C). Cell-cycle program expression was also positively associated with the local density of these four lymphocyte-rich hubs (partial r = 0.01 to 0.02, all FDR < 10^-4^) (Figure S11D). In contrast, malignant cells near T cell exclusion hubs had lower cell-cycle and antigen-presentation gene expression, reduced melanocytic marker expression, and greater expression of neural crest-like genes and the cell-cycle inhibitors CDKN2A and CDKN2B (Figure S11E). The reduced cell-cycle activity in these neighborhoods was consistent with previous observations of lower immune infiltration in regions containing quiescent cancer cells^38^.

Given the association between malignant cell identity and immune infiltration, we next examined how the relationship between antigen presentation and neighboring T cells varied across malignant identity classes. Within melanocytic cells, MHC-I and MHC-II expression were positively associated with local tumor-reactive CD8 T cell density (Figure S11F-H). FOXP3+ regulatory CD4 T cell density was associated with MHC-II expression but not MHC-I expression. In neural crest-like cells, the MHC-I association with tumor-reactive CD8 T cell density persisted, whereas the MHC-II association was lost. Neither association was consistently observed in undifferentiated cells.

Because CD8 T cell-derived IFNG can induce antigen presentation in malignant cells, we asked whether differences between identity classes persisted among malignant cells with no T cell within 200 µm. Among these cells, MHC-I expression remained highest in melanocytic cells and was lower in both neural crest-like and undifferentiated cells (Figure S11I). These findings link malignant differentiation state to differences in antigen presentation that are not fully explained by local T cell abundance.

### Malignant cell external state programs

We next examined whether malignant cells within the same broad identity class occupied similar ligand environments. As expected, interferon-stimulated cancer cells had ligand environments enriched for immune cytokines and chemokines, including ESP7 (CCL3, CCL4, CCL5, IFNG) and ESP18 (CXCL9, CXCL10, CXCL11) (Figure S12A). Interferon-stimulated cancer cells also had enrichment for ESP9 (GDF15, VEGFA, VEGFB), potentially representing a stress response to anti-tumor immune pressure. We noted that melanocytic cancer cells were also enriched for immune cytokine-rich external state programs.

In contrast, neural crest-like malignant programs exhibited substantial heterogeneity in their associated ligand environments. For example, neural crest program m12 (GREB1, CTNNA2) was positively correlated with immune cytokine ESPs whereas neural crest program m5 (CDH19, SOX5) was negatively correlated with most immune-associated ESPs. We therefore asked whether this heterogeneity was also reflected in the composition of malignant spatial neighborhoods between immune effector and T cell exclusion hubs. To do so, we assessed how strongly each malignant internal state program correlated with T cell exclusion hub density and immune effector hub density (Figure 6D). Across malignant programs, associations with immune effector hubs and T cell exclusion hubs were inversely related. While melanocytic programs were generally associated with immune effector hubs, different neural crest programs spanned the full range of highly immune-infiltrated regions and strongly immune-excluded regions. Neural crest m12 (GREB1, CTNNA2) was the most correlated malignant program with the immune effector hub, while neural crest program m5 (CDH19, SOX5) was the most correlated program with the T cell exclusion hub. Even within the same sample, m12 and m5 showed strongly distinct spatial patterns in cancer cells (Figure 6E). Thus, neural crest-like malignant identity alone does not define a uniformly immune-excluded state; rather, distinct transcriptional programs within this identity class are associated with markedly different immune and ligand environments.

### Cell-cell interactions along the neural crest de-differentiation trajectory

Given the heterogeneity in ESPs and immune neighborhoods between neural crest programs m5 and m12, we sought to more deeply examine the transcriptional heterogeneity underlying these states. We found that m12 (GREB1, CTNNA2), the most highly immune-infiltrated neural crest state, still retained some melanocytic identity and antigen presentation machinery compared with m5 (CDH19, SOX5), which had fewer immune cells nearby and appeared more de-differentiated (Figure S12B). This raised the possibility that the contrasting immune environments of neural crest-like cells reflect differences in their extent of de-differentiation.

To examine this possibility, we scored all neural crest cancer cells on a transitory-melanocytic axis and an undifferentiated-neural crest axis and fit a de-differentiation trajectory (Figure 6F). The trajectory captured a continuum of gene expression changes. Patients differed in their distributions along it, but cells from most patients covered a broad portion of the trajectory (Figure 6G, Figure S12C). Immune-infiltrated program m12 had the lowest trajectory score, corresponding to cancer cells early on the de-differentiation trajectory from melanocytic-like to undifferentiated (Figure S12D). Immune-excluded program m5 was more de-differentiated on the trajectory, representing a less melanocytic-like state.

Finally, we asked how the immune and stromal environments of neural crest-like malignant cells varied along the inferred de-differentiation trajectory. We found that tumor-reactive CD8 T cell density was highest early in the trajectory, before decreasing as cancer cells became more de-differentiated (Figure 6H-I). In contrast, SPP1+ macrophage and POSTN+ fibroblast densities were relatively low around early neural crest cancer cells and increased with neural crest de-differentiation. At the immune hub level, we found that increased neural crest de-differentiation was correlated with a higher density of the T cell exclusion hub and, more weakly, the TLS-like hub, while neural crest cells earlier in their de-differentiation trajectory were associated with immune effector hubs, stem-immunity hubs, immune cycling hubs, and vascular hubs (Figure S12E). Together, these analyses placed more de-differentiated neural crest states in neighborhoods enriched for SPP1+ macrophages and POSTN+ fibroblasts and depleted of tumor-reactive CD8 T cells. This association raised the question of whether signals from the exclusion hub could contribute to malignant cell de-differentiation and immune evasion. To investigate this possibility, we next integrated our spatial observations with independent experimental datasets to identify candidate environmental regulators of malignant cell state.

### AI agent-driven Melanoma Discovery Environment for cross-dataset reasoning

Our spatial analyses identified numerous associations between cellular states, local ligand environments, and multicellular organization, raising questions about the molecular interactions underlying these relationships. Investigating these interactions requires integrating evidence across complementary experimental systems. For example, identifying how a ligand may influence malignant cell state can require knowledge of its receptors and downstream signaling pathways, experimental measurements of cellular responses to the ligand, and genetic perturbations of candidate cell-state regulators. Although many such datasets are increasingly available, they are generated in different biological contexts and are rarely analyzed together to address specific biological questions.

Recent advances in AI agents provide an opportunity to systematically investigate these relationships across disparate datasets. However, moving beyond literature synthesis toward biological discovery requires environments that equip agents not only with existing biological knowledge, but also with experimental data, analytical tools, and sufficient scientific context to formulate hypotheses, perform analyses, and refine hypotheses based on their results. This challenge is especially pronounced in spatial genomics, where understanding multicellular interactions requires reasoning across cellular states, spatial organization, extracellular signaling, and functional perturbations. We reasoned that deeply characterized spatial atlases, coupled with analytical tools and complementary biological datasets, could provide a foundation for such discovery environments, wherein agent-driven hypothesis generation and testing enable iterative biological investigation and discovery.

To implement this approach, we developed the Melanoma Discovery Environment, an agent-driven analysis resource centered on our Slide-tags melanoma cohort (Figure 7A). The Slide-tags dataset provides the fine-grained cell states, immune hubs, external state programs, and malignant transcriptional programs characterized in this study, together with computational tools and agentic skills for spatial and transcriptional analysis. We connected this resource to 56 independent data resources spanning human genetics, primary literature, signaling and regulatory databases, single-cell atlases, functional genomic screens, cytokine response dictionaries, and clinical tumor cohorts. Each resource is organized as a module with tools for querying and analyzing its contents, alongside documentation explaining which biological questions it can address, when it is useful, and what conclusions its data can and cannot support.

**Figure 7.**
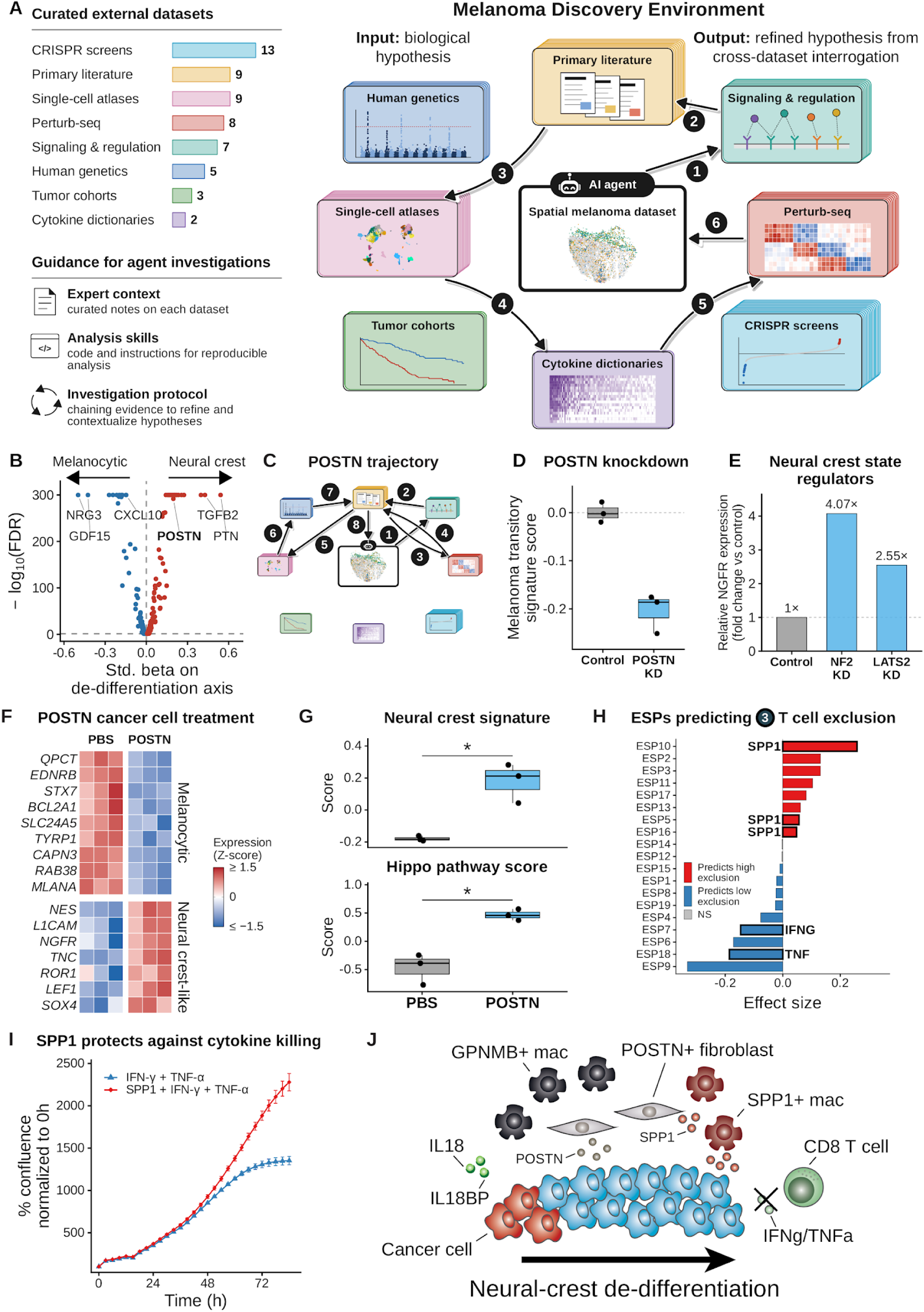
Melanoma Discovery Environment enables cross-dataset reasoning and investigation. (A) Overview of the Melanoma Discovery Environment. An AI agent starts from a biological hypothesis drawn from the spatial melanoma dataset and interrogates 56 curated external datasets, grouped into eight resource classes (left, number of datasets in each class). Numbered arrows illustrate one example cross-dataset reasoning path through these resources, which returns a refined hypothesis informed by each analyzed dataset. Each investigation is guided by curated notes on each dataset, analysis skills with code and instructions, and an investigation protocol for chaining evidence. (B) Neighborhood ligands associated with malignant cell de-differentiation. Points show standardized coefficients from linear models of de-differentiation score on each ligand’s neighborhood expression across malignant cells, with sample as a fixed effect. Colored points have Benjamini-Hochberg FDR < 0.05. (C) Agent investigation of the POSTN association in (B), drawn on the resource classes of (A). (D) Tsoi melanoma transitory signature score in control versus POSTN knockdown samples (GSE66948, n = 3 per group), as scored by the agent. Each point is one sample. (E) Relative NGFR expression after NF2 or LATS2 knockdown in A375 cells (PerturbFate CRISPRi, DMSO). Values are the published fold change versus control, with control set to 1. (F) Melanocytic and neural crest-like genes differentially expressed in MeWo melanoma cells treated for 24 h with POSTN or PBS (bulk RNA-seq, n = 3 per condition, DESeq2 adjusted p < 0.05). Color shows expression z-scored across samples. (G) Tsoi et al. neural crest-like signature score (top) and Hippo pathway gene score (bottom) in the samples from (F). *p < 0.05, Welch’s t test. (H) ESP usage associated with T cell exclusion hub density in neural crest malignant cells. Bars show effect sizes from linear models of hub density on each ESP’s usage, with sample as a fixed effect. Colored bars have Benjamini-Hochberg FDR < 0.05. ESPs whose top ligands include SPP1, IFNG, or TNF are labeled. (I) Confluence of LOXIMVI melanoma cells treated with SPP1, IFN-γ, and TNF-α, measured by IncuCyte and normalized to 0 h. Points show the mean of n = 4 wells per condition across 3 independent experiments. (J) Proposed model of the T cell exclusion hub. SPP1+ and GPNMB+ macrophages and POSTN+ fibroblasts surround cancer cells, which are colored by state from melanocytic (red) to neural crest-like (blue). The arrow marks progressive de-differentiation toward the neural crest-like state. In this model, POSTN from fibroblasts promotes this de-differentiation, SPP1 both partially induces the POSTN+ fibroblast state and protects cancer cells from the IFN-γ and TNF-α released by CD8 T cells, and IL18BP limits IL18-drive immune activation.

Within this environment, agents can develop and evaluate hypotheses through successive analyses across datasets. An observation in the Slide-tags data can motivate a hypothesis, which can then be examined using independent perturbation data or signaling resources. Supporting or conflicting results can prompt the agent to revise its explanation, consider alternatives, and select the next dataset and analysis that could distinguish between them. Agents can then return to our collected melanoma dataset to ask whether the proposed mechanism is consistent with the observed cell states and spatial relationships. This iterative process connects evidence across experimental systems to refine biological hypotheses and prioritize them for experimental testing. We applied this framework to two questions emerging from our melanoma analyses: identifying extracellular signals that may promote malignant cell de-differentiation and investigating how signaling within T cell exclusion hubs may protect malignant cells from inflammatory stress.

### POSTN promotes de-differentiation of melanoma cells

We first used the Melanoma Discovery Environment to investigate extracellular signals that may contribute to malignant cell de-differentiation. To nominate candidate signals, we regressed malignant cell de-differentiation scores against ligand expression in neighboring cells, revealing extracellular factors associated with more de-differentiated states (Figure 7B). We selected the top 15 ligands and assigned a separate agent to investigate each within the Melanoma Discovery Environment. Each agent examined independent experimental datasets and the literature for evidence that its assigned ligand could promote melanoma de-differentiation, using cross-dataset analyses to develop and evaluate potential mechanisms (Figure S13A). Detailed agent traces for all 15 ligands are available as part of the interactive portal.

We first examined the agentic trajectory of POSTN because it connected the malignant cell trajectory to the fibroblast component of the T cell exclusion hub. POSTN+ fibroblasts accumulated around more de-differentiated malignant cells, and our ligand perturbation experiments showed that SPP1 could induce POSTN expression in primary melanoma fibroblasts. We therefore examined whether the agent’s investigation provided independent evidence that POSTN could influence malignant cell state.

In a single cross-dataset investigation, the agent’s analysis connected POSTN perturbation data from breast cancer with independent genetic perturbations of melanoma cell-state regulators, nominating a potential mechanism for this interaction (Figure 7C). To do so, the agent first queried OmniPath and UniProt to identify known POSTN receptors and downstream signaling pathways, then located a published transcriptomic dataset from breast cancer cells where POSTN was knocked down and gene expression changes were measured^39^. The paper reported that tumor-intrinsic POSTN acts through integrin signaling to maintain breast cancer cells in a stem-like state. Reanalysis of this dataset by the agent showed that POSTN knockdown decreased expression of a melanoma transitory-state signature, a change relevant to melanoma de-differentiation in an independent cancer model (Figure 7D). To investigate how POSTN might influence melanoma cell state, the agent analyzed PerturbFate, a published Perturb-seq dataset of melanoma cell-state regulation^40^. Knockdown of either NF2 or LATS2 shifted melanoma cells toward a de-differentiated state and increased expression of the neural crest marker NGFR (Figure 7E). Both genes encode components of the Hippo pathway, a signaling pathway that normally restrains YAP and TAZ, two proteins that interact with transcription factors to activate downstream pathway gene expression. The agent then identified published evidence that POSTN can signal through integrin receptors and the kinase SRC to increase YAP/TAZ activity^41^. This suggested a mechanism that could account for both the response to POSTN in breast cancer cells and the shift toward neural crest-like states in the melanoma screen. The agent proposed that cell-extrinsic POSTN could promote melanoma de-differentiation by activating YAP and TAZ through integrin-SRC signaling.

To independently evaluate the agent-generated hypothesis, we analyzed bulk RNA-seq data that we generated from POSTN-treated melanoma cells and that was not available to the agent during its investigation. Consistent with the agent’s prediction, POSTN treatment increased the expression of neural crest-like melanoma transcriptional programs, alongside increased expression of Hippo pathway signaling genes (Figure 7F-G). These results provide experimental support for the agent-generated hypothesis that POSTN promotes neural crest de-differentiation potentially through Hippo pathway signaling. The involvement of the proposed integrin-SRC-YAP/TAZ signaling axis remains to be directly tested.

After showing experimentally that POSTN induced neural crest-like programs in melanoma cells, we returned this result to the Melanoma Discovery Environment and asked the agent to place it in a broader biological context. The agent identified a parallel in a single-cell atlas of normal human melanocyte development^42^. Although the study did not discuss POSTN, the agent found in the paper’s supplementary tables that melanocyte stem cells expressed higher levels of POSTN, the neural crest marker NGFR, and the integrin subunit ITGB1 than differentiated melanocytes, which expressed higher levels of MITF and SOX10 (Figure S13B). This comparison links POSTN expression to an immature state in normal melanocyte development. In our spatial melanoma dataset, fibroblasts were a major source of POSTN and were enriched near neural crest-like malignant cells in the T cell exclusion hub (Figure S13C). This raises the possibility that POSTN+ fibroblasts supply neighboring melanoma cells with a signal that melanocyte stem cells normally produce themselves, helping sustain a neural crest-like malignant state.

Taken together, our spatial analyses linked POSTN+ fibroblasts in the T cell exclusion hub to more de-differentiated neural crest-like melanoma cells. The agent proposed that fibroblast-derived POSTN could promote this state through Hippo pathway signaling. Although previous work has linked POSTN to cancer stem cell maintenance and invasion, we found no prior study showing that extracellular POSTN induces a neural crest-like transcriptional program in melanoma^43,44^. Consistent with the agent’s prediction, melanoma cells showed increased expression of this program after 24 hours of POSTN treatment. The agent’s analysis of normal melanocyte development further suggested that fibroblasts in melanoma may supply a signal that melanocyte stem cells themselves express during development. More broadly, this investigation illustrates how agents operating within the Melanoma Discovery Environment can connect spatial observations with published perturbation datasets, signaling resources, and primary literature to generate mechanistic hypotheses that can be evaluated experimentally.

### SPP1 protects melanoma cells from IFNγ- and TNFα-induced growth inhibition

A second question emerging from our spatial analyses was why more de-differentiated neural crest-like melanoma cells preferentially occupied immune-excluded regions of the tumor. Although reduced antigen presentation in these malignant states could partially explain their diminished T cell infiltration, we wondered whether extracellular factors produced within T cell exclusion hubs might also protect malignant cells from antitumor immune activity, thus blocking the positive feedback loop that drives extensive T cell infiltration.

SPP1 was a component of multiple ESPs associated with neural crest-like malignant cells in T cell exclusion hubs (Figure 7H). Moreover, our earlier analyses revealed that SPP1+ and GPNMB+ macrophages were associated with both IFNγ-responsive and TGFB1-responsive POSTN+ fibroblasts, positioning these macrophage populations at potential transition zones between immune-active and immune-excluded tissue environments. Given the association of SPP1 with these environments, we asked whether SPP1 could directly alter malignant cell responses to inflammatory cytokines. To test this, we co-treated human melanoma cells with SPP1 while also exposing them to IFNγ and TNFα (Figure 7I, Figure S13D). Interestingly, SPP1 cotreatment partially protected melanoma cells from IFNγ- and TNFα-induced growth inhibition and killing, demonstrating a previously underappreciated role for SPP1 in promoting malignant cell resistance to immune cytokines.

To investigate how SPP1 might confer this protection and provide more independent context, we provided an agent in the Melanoma Discovery Environment with our spatial observations and perturbation results. The agent identified CD44, a known SPP1 receptor^45^, as a candidate mediator and examined whether independent perturbation data supported a role for CD44 in malignant cell resistance to immune attack (Figure S13E). Reanalysis of published functional genomic screens showed that CD44 knockout sensitized melanoma cells to T cell-mediated killing^46^. The agent also identified experimental evidence that CD44 activation protected malignant cells from CD8 T cell cytotoxicity^47^. These findings connected a potential SPP1 receptor to an immune-resistance phenotype in independent experimental systems, nominating SPP1-CD44 signaling as a mechanism to test.

The agent then examined how SPP1 signaling might relate to the broader macrophage-fibroblast niche and what could regulate its production. Studies of scar-associated macrophages and fibroblasts implicated SPP1-CD44 interactions in tissue remodeling^13,48^, suggesting a possible connection between the protective effect on malignant cells and the stromal responses observed in our fibroblast experiments. The agent also identified human genetic associations between SPP1 and systemic lupus erythematosus^49,50^. These associations provided additional evidence linking SPP1 to immune and inflammatory regulation. Querying a published cytokine response dictionary further showed that GM-CSF induced SPP1 expression in human monocytes, nominating an upstream signal that could contribute to SPP1 production in the myeloid compartment^51^. These agent analyses nominated CD44 as a candidate mediator of SPP1-associated immune resistance in melanoma and GM-CSF as a potential upstream regulator of myeloid SPP1 expression. The links to tissue remodeling and autoimmunity placed this proposed role in melanoma within a broader context of immune regulation.

The POSTN and SPP1 investigations illustrate two complementary ways to connect spatial observations with experimental evidence in the Melanoma Discovery Environment. For POSTN, the agent began with a spatial association and drew on independent perturbation datasets to predict that POSTN could promote a less differentiated melanoma cell state. Our experiment supported this prediction, and returning the result to the agent revealed a parallel with POSTN expression in developing melanocyte stem cells. For SPP1, the agent began with our finding that SPP1 partially protected melanoma cells from IFNγ- and TNFα-induced growth inhibition and identified CD44 as a candidate mediator and GM-CSF as a potential regulator of myeloid SPP1 expression. Alongside our finding that SPP1 induced components of the POSTN+ fibroblast program, these results suggest how macrophage- and fibroblast-derived signals in the T cell exclusion hub could contribute to stromal remodeling, malignant cell plasticity, and resistance to inflammatory cytokines (Figure 7J).

## DISCUSSION

Single-cell genomics has revealed the diversity of transcriptional states in individual cells, while spatial genomics has shown how these cells organize into multicellular tissue niches. Here, we introduce external state programs (ESPs) as a molecular link between these two levels of biological organization. By leveraging the high transcriptomic resolution of Slide-tags, we were able to map fine-grained cellular states within intact tissues and characterize the extracellular signaling environments associated with their spatial organization. Unlike traditional ligand-receptor approaches that focus on individual signaling interactions, ESPs capture groups of ligands that spatially co-vary across multicellular neighborhoods. These ligands are often produced by different cell types, suggesting that external state programs represent coordinated signaling activities emerging from multicellular communities. Our identification of 19 ESPs across six recurrent multicellular hubs provides an atlas of the extracellular signals associated with key cellular states and immune structures in metastatic melanoma, offering a framework for investigating how intercellular communication shapes tissue organization.

Our analysis of CD8 T cells illustrates the value of connecting fine-grained internal states with their extracellular environments and spatial niches. We found that tumor-reactive CD8 T cells occupied distinct but spatially connected immune hubs, with shared clonotypes spanning stem-like, non-stem-like, and cycling states. Different extracellular signaling programs were associated with T cell exhaustion and with loss of stem-like properties, suggesting that these aspects of T cell differentiation may be influenced by overlapping but distinct environmental signals. We also found that tumor-reactive and bystander CD8 T cells occupied different ligand environments, with tumor-reactive cells exposed to both immune-activating and potentially suppressive programs. In contrast to the lymphocyte-rich immune hubs, T cell exclusion hubs contained few CD8 T cells. These observations suggest that the extracellular signaling environment may influence the functional states of T cells within tumors as well as their recruitment and spatial organization. More broadly, our characterization of ligands associated with fine-grained T cell states provides candidates for understanding and potentially manipulating antitumor immune responses.

A central finding of our study was the identification of a T cell exclusion hub comprising SPP1+ and GPNMB+ macrophages together with POSTN+ fibroblasts. Although similar macrophage-fibroblast niches have been described across solid tumors, we resolved two transcriptionally distinct macrophage populations occupying different interfaces between the malignant and stromal compartments. Our findings suggest that multiple complementary signaling mechanisms may contribute to the formation and maintenance of these immune-excluded environments. Malignant cell-derived IL18BP was associated with reduced macrophage IL18 responses, while SPP1+ and GPNMB+ macrophages were associated with fibroblasts exhibiting both inflammatory and tissue-remodeling responses. Experimentally, we identified several ligands capable of inducing immune exclusion-associated fibroblast programs, with SPP1 promoting a particularly collagen-rich extracellular matrix response, possibly creating a niche that physically restricts T cell infiltration. Our finding that SPP1 induced POSTN expression in fibroblasts, coupled with prior evidence that POSTN can induce GPNMB expression in macrophages, suggests that signals from each population may help shape the state of the other within the T cell exclusion hub^52^. We further found that increasing melanoma de-differentiation was associated with greater abundance of SPP1+ macrophages and POSTN+ fibroblasts and declining T cell infiltration. Our subsequent experiments suggested that ligands within these environments may also directly influence malignant cell behavior, with POSTN promoting neural crest-like transcriptional programs and SPP1 protecting melanoma cells from IFNγ- and TNFα-induced growth inhibition. Together, these findings suggest that immune exclusion may be an actively maintained tissue state in which coordinated extracellular signaling promotes stromal remodeling, malignant cell plasticity, and resistance to inflammatory pressure. Such interactions could establish self-reinforcing multicellular environments that support tumor immune evasion. Disrupting the signaling interactions that maintain these environments may therefore provide opportunities to alter the organization of the tumor microenvironment, rather than targeting individual immunosuppressive cell populations in isolation.

Beyond the biological insights obtained from our melanoma cohort, we sought to extend the utility of our dataset by developing an AI agent-driven Melanoma Discovery Environment. Rich spatial genomics datasets contain substantially more biological information than can be explored within a single manuscript, and many additional discoveries may emerge when these observations are considered alongside the growing collection of publicly available biological evidence. Our discovery environment connects the Slide-tags melanoma dataset, including its cell states, ESPs, spatial niches, and analysis tools, to 56 external resources spanning functional genomic screens, cell atlases, human genetics, signaling databases, and primary literature. We showed how agents operating within this environment could identify POSTN as a candidate regulator of melanoma de-differentiation and connect independent experimental evidence to propose a potential integrin-SRC-YAP/TAZ signaling mechanism. Our POSTN treatment experiment supported the predicted shift toward neural crest-like programs, although the proposed signaling mechanism remains to be tested directly. We envision that publishing datasets within such environments could fundamentally expand how genomic resources are accessed and reused. Rather than requiring researchers to independently download, process, and integrate multiple datasets, these environments could allow scientists to investigate their own biological questions directly, drawing on the analytical methods and biological knowledge developed in the original study while reasoning across complementary evidence from the broader scientific literature. Furthermore, as additional datasets and experimental resources become available, the biological questions that can be addressed using an existing large-scale dataset could continue to expand well beyond those investigated in the original publication.

Several limitations of our approach motivate future investigations. ESPs are inferred from spatial variation in ligand-encoding transcripts and therefore do not directly measure extracellular ligand concentrations or receptor activation. As illustrated by the discordance between IL18 expression and transcriptional response, local signaling activity can depend on additional layers of regulation that are not captured by ligand expression alone. Moreover, while our spatial analyses identify associations between ligand environments and cellular states, determining the directionality of these interactions will require systematic perturbations. An important future direction will be to investigate how combinations of ligands within and across ESPs act cooperatively or antagonistically to regulate cellular states, and whether perturbing these programs can alter multicellular tissue organization.

More broadly, our work highlights the importance of understanding cells not as isolated transcriptional entities, but as members of multicellular communities whose functions are continuously shaped by their surrounding environments. The state of an individual cell reflects the integration of multiple extracellular signals, while the collective signaling activities of neighboring cells contribute to the organization and maintenance of tissue niches. Just as cell-intrinsic transcriptional programs provide a framework for understanding the functional organization of individual cells, external state programs may provide a framework for understanding the functional organization of multicellular environments. We anticipate that extending the ESP framework across tissues, disease contexts, and perturbation datasets will reveal general principles of multicellular signaling and organization. By making these data and analytical frameworks accessible through AI-driven discovery environments, we hope to enable broader exploration of how extracellular signaling coordinates cellular states and tissue structures, ultimately helping to identify strategies for redirecting multicellular environments toward desired biological functions.

## RESOURCE AVAILABILITY

### Lead contact

Further information and requests for resources and reagents should be directed to and will be fulfilled by the lead contact, Fei Chen.

### Materials availability

This study did not generate new unique reagents.

### Data and code availability

Raw sequencing data from de-identified human subject specimens will be released to dbGaP upon publication.

We will also provide an interactive portal with the data underlying relevant figures in the manuscript. Because the study reports many cell states, ligands, and programs across several data types, the portal will let readers look up a gene or ligand across all analyses and interact directly with each plot from the study.

The code used to reproduce each main and supplementary figure from this manuscript will be available on GitHub upon publication, alongside the code underlying the Melanoma Discovery Environment. An interactive Melanoma Discovery Environment user interface will also be available upon publication, as will a computational package to define external state programs from spatial transcriptomics data (ESPlorer). An updated version of the Slide-tags processing pipeline is available now on GitHub (https://github.com/kabanovskyd/slidr).

## ACKNOWLEDGMENTS

Most importantly, we would like to express our deep gratitude to the patients and their families for making this study possible. We also thank members of the Chen lab for helpful discussions, especially Kevin Chao, Andrew Russell, and Daniel Lesman. The Melanoma Discovery Environment component of this work was enriched by conversations with Yajit Jain, Shantanu Singh, and Blake Lash. J.A.W. was supported by the Canadian Institutes of Health Research Doctoral Foreign Study Award, BroadIgnite, and the Anthropic AI for Science Program. C.W.W. was supported by funding from NIH T32AR007258. B.L. is supported by a Cancer Research Institute Immuno-Informatics Postdoctoral Fellowship. The Massachusetts General Hospital team acknowledges the support of the Adelson Medical Research Foundation (AMRF) in support of this research. N.H. is the David P. Ryan, MD, endowed Chair. F.C. acknowledges support from the Burroughs Wellcome Fund CASI award, the Merkin Institute, the New York Stem Cell Foundation, the Pershing Square Foundation and funding from the NIH (1R01HG013336, R01HG010647).

## AUTHOR CONTRIBUTIONS

J.A.W., M.S., N.H., and F.C. conceived the study. W.A.M., A.R.L., T.S., R.J.S., S.C., and G.M.B. collected the patient samples. J.A.W., D.A., Y.B., and G.B.C. processed the patient samples and collected the spatial data. J.A.W., Y.K., and G.B.C. collected the ligand response signature data. J.A.W., Q.G., and D.A.K. performed pre-processing of the spatial data. J.A.W. performed analysis and visualization, with help from J.W., D.S., J.L., and B.L. J.A.W. and C.W.W. performed the POSTN and SPP1 experiments. J.A.W. created the Melanoma Discovery Environment. J.A.W., E.S.L., M.S., N.H., and F.C. wrote the original manuscript, and all authors reviewed and edited the manuscript.

## DECLARATION OF GENERATIVE AI TOOL USAGE

During the preparation of this work, the authors used Claude, ChatGPT, and Gemini for writing code, as well as editing, re-wording, and proofreading of the manuscript text. Claude and ChatGPT were used extensively in the Melanoma Discovery Environment to perform analyses, generate hypotheses, and test the hypotheses against orthogonal datasets. After using these tools, the authors reviewed and edited the content and take full responsibility for their outputs.

## METHODS

### Experimental model and subject details

#### Human samples

Under a protocol approved by the Dana-Farber/Harvard Cancer Center Institutional Review Board (DF/HCC 11-181) and Broad Institute (FWA00014055), patients in this study with metastatic melanoma at Massachusetts General Hospital provided written informed consent for tumor collection and genomic profiling.

### Method details

#### Human tumor specimens

We profiled fresh-frozen and formalin-fixed paraffin-embedded (FFPE) tumor blocks with Slide-tags and Visium HD. Fresh-frozen tumors were stored at -80°C and FFPE blocks at 4°C until sectioning and profiling.

#### Slide-tags procedure

Slide-tags was performed as previously described to spatially barcode nuclei before extraction from the tissue^9,53^. Fresh-frozen nuclei were profiled using either the Chromium Next GEM Single Cell 5’ Kit v2 (10x Genomics, PN-1000263) or the Chromium GEM-X Single Cell 5’ Kit v3 (10x Genomics, PN-1000699), following the Chromium Next GEM Single Cell 5’ v2 Cell Surface Protein User Guide (CG000330, Rev F) or the Chromium GEM-X Single Cell 5’ Reagent Kits v3 User Guide (CG000734, Rev A), respectively. At step 2.2a of both protocols, 1 μl of 0.3 μM spike-in primer (5′-GTGACTGGAGTTCAGACGT-3′) was added and cDNA primers (PN-2000089) were used in place of Feature cDNA Primers 4 (PN-2000277). Spatial barcode indexing was performed similarly to step 6.1, but Dual Index Plate TT Set A was used in place of Dual Index Plate TN Set A. We performed 12 cycles of PCR according to step 6.1 conditions. A double-sided SPRI (0.6× then 1.2×) was conducted for post sample index PCR size selection. While nuclei profiled using 5’ v2 were isolated using our previously published Triton-based extraction buffer method^9^, nuclei profiled using 5’ v3 were isolated using Minute™ Single Nucleus Isolation Kit for Neuronal Tissues/Cells (Invent Biosciences, Cat #: BN-020). One fresh-frozen sample (s16) was profiled using the Trekker 5C Single-Cell Spatial Mapping Kit before performing 5’ v3 nuclei profiling (Takara Bio USA, Cat. Nos. SK014 & SK031). FFPE Slide-tags was conducted using the Trekker FX Single-Cell Spatial Mapping Kit (Takara Bio USA, Cat. Nos. SK023, SK024 & SK025) before downstream profiling with 10x Genomics GEM-X Flex v1 probe-based single-nucleus RNA-seq.

#### Visium HD procedure

Capture-based Visium HD (fresh-frozen sections) followed the Visium HD 3’ Spatial Gene Expression User Guide (CG000805), and probe-based Visium HD (FFPE sections) followed the Visium HD Spatial Gene Expression 2.0 User Guide (CG001679, Rev B). Processing and sequencing followed the manufacturer’s recommendations.

#### T cell receptor enrichment from Slide-tags 5’ snRNA-seq data

For s16, TCR alpha and beta chain sequences were enriched from the 5’ snRNA-seq cDNA library with the Chromium Single Cell Human TCR Amplification Kit (PN-1000252).

#### Primary melanoma-derived fibroblast ligand response dictionary

Primary cancer-associated fibroblasts (CAFs) isolated from a human melanoma specimen were obtained from BioIVT (catalog no. HUMANCAF-0003051, donor ID 3009441) and cultured in DMEM with 10% FBS without antibiotics. Three days before treatment, one vial of 1×10^6 cells was thawed and expanded in a 60 mm dish. The day before treatment, cells were seeded at 10,000 cells per well in 190 µl of medium in uncoated 96-well plates, leaving the outer wells empty. Cells were treated with one of nine recombinant human proteins: TGF-β1 (PeproTech, 100-21C), activin A (INHBA; BioLegend, 796204), PDGF-BB (PeproTech, 100-14B), PDGF-CC (PeproTech, 100-00CC), IL-1β (R&D Systems, 201-LB), IFN-γ (BioLegend, 570202), WNT5A (R&D Systems, 645-WN), progranulin (PGRN, encoded by GRN; MedChemExpress, HY-P74618A) and osteopontin (SPP1; BioLegend, 557106, low-endotoxin). Lyophilized proteins were reconstituted to 100 µg/ml according to the manufacturer’s instructions (TGF-β1 in 10 mM citric acid, pH 3.0; the others in sterile water or PBS with 0.1% BSA), aliquoted and stored at −80 °C. Activin A, IFN-γ and SPP1 were supplied as carrier-free liquids and were aliquoted directly. On the day of treatment, each ligand was diluted to a 20x working solution in water with 0.1% BSA, and 10 µl was added to each well, for final concentrations of 100 ng/ml for TGF-β1, activin A, PDGF-BB, PDGF-CC, IL-1β and IFN-γ, 500 ng/ml for WNT5A and PGRN, and 1 µg/ml for SPP1. Each ligand was added to one well, and three wells received PBS as vehicle controls. We chose saturating doses, following the scheme of the cytokine dictionary (Cui et al. 2024), with higher doses of WNT5A, PGRN and SPP1 because of their lower potency. Cells were harvested after 24 hours. Medium was removed, wells were rinsed with 50 µl of PBS, and cells were dissociated in 25 µl of TrypLE for 5 minutes at 37 °C. TrypLE was quenched with an equal volume of DMEM with 10% FBS. Cells were transferred to a deep-well plate, diluted in PBS and pelleted at 400 × g for 5 minutes at 4 °C, then fixed in the plate according to the 10x Genomics demonstrated protocol for plate-based fixation (CG000833, Rev A). Fixed cells from each well were hybridized with the whole-transcriptome probe set in a single reaction per condition and labelled with a distinct Set A barcode oligo. Barcoded samples were pooled, washed together and loaded into a single lane following the GEM-X Flex v2 user guide (CG000835, Rev B). We used Flex v2 because it minimizes technical variation between sample barcodes^54^.

#### POSTN treatment and bulk RNA-sequencing of MeWo melanoma cells

MeWo human melanoma cells were seeded at 30,000 cells per well in flat-bottom 96-well plates in RPMI supplemented with 10% FBS and penicillin–streptomycin. MeWo was chosen to represent a melanocytic-like melanoma cell line. After overnight culture, cells were treated with 500 ng/ml periostin (POSTN) or an equal volume of PBS for 24 hours, with three wells per condition. Cells were lysed in Buffer RLT Plus containing DTT, and total RNA was isolated from each well using the RNeasy Plus Mini Kit (Qiagen). Bulk RNA-seq libraries were prepared with an adapted version of our previously described protocol^55^. Briefly, for each sample, 1 µl of total RNA was reverse transcribed with an oligo(dT) primer, a template-switching oligonucleotide, and Maxima reverse transcriptase. cDNA was amplified with KAPA HiFi HotStart ReadyMix and purified with SPRI beads. For each library, 0.6 ng of cDNA was tagmented with Nextera reagents, indexed by 12 cycles of PCR, and purified by 0.6× SPRI cleanup. Libraries were sequenced to a target depth of 30 million reads.

#### SPP1 immune-cytokine challenge experiment

A375 and LOXIMVI human melanoma cells were seeded at a density of 5,000 cells per well in flat-bottom 96-well plates and cultured in complete growth medium. A375 and LOXIMVI cells were chosen to represent neural crest-like and undifferentiated melanoma cell lines, respectively. Cells were treated with recombinant human SPP1 (500 ng/mL), alongside 100 ng/mL of recombinant human IFN-γ and TNF-α (carrier-free). Cell growth was monitored using the IncuCyte® Live-Cell Analysis System (Sartorius) by acquiring phase-contrast images with a 10× objective at 3-hour intervals across four regions per well. The percentage confluence for each well was calculated according to the IncuCyte® Basic Analyzer guidelines. Confluence was normalized to each well’s value at 0 h and is shown as the mean and standard error across wells from three independent experiments.

### Quantification and statistical analysis

#### Slide-tags data processing

Fresh-frozen Slide-tags 5′ snRNA-seq reads were aligned to GRCh38-2020-A with Cell Ranger (10x Genomics, v7.2.0 for v2 libraries and v8.0.1 for v3 libraries), including intronic reads. After ambient RNA removal with CellBender v0.3.0^56^, retained nuclei were spatially positioned as previously described^9^. Spatial barcodes were clustered per nucleus with DBSCAN (eps = 100, minPts = 3–26 per sample). We selected minPts to maximize the fraction of nuclei with a single cluster and assigned each such nucleus its UMI-weighted centroid. For samples s4 and s6, nuclei from the two GEM wells per sample were combined after positioning. In Seurat v5, we normalized counts to 10,000 UMIs per nucleus, log-transformed them, and centered and scaled the 2,000 most variable genes selected by variance-stabilizing transformation^57^. We used the top 30 principal components for UMAP and Louvain clustering. Sample s16 was spatially barcoded with Trekker 5C, profiled with 10x GEM-X 5’ chemistry, and processed separately. Ambient RNA was removed with CellBender, and nuclei were positioned as above. We removed nuclei with fewer than 500 UMIs or more than 20% mitochondrial reads and then kept the largest DBSCAN cluster of nucleus coordinates (eps = 100 µm, minPts = 10), leaving 25,236 nuclei. Labels were transferred from the fresh-frozen cohort (Seurat *FindTransferAnchors*, dims 1:30) and refined by co-clustering each compartment with the cohort. The three FFPE Slide-tags sections were profiled as Flex v1 probe-barcode libraries. Each library was ambient-corrected with CellBender, and nuclei were positioned with Trekker Merger v1.4.3. Counts were log-normalized, the top 2,000 variable genes were used for PCA, and samples were integrated with Harmony^58^ before clustering. Cell types were assigned by label transfer from the fresh-frozen cohort (*FindTransferAnchors*, dims 1:30, PCA projection on shared genes) and checked by manual review of marker genes.

#### Slide-tags quality control

Of 644,151 cell barcodes called across fresh-frozen samples, we retained nuclei with 500-10,000 UMIs, at least 400 detected genes, ≤5% mitochondrial UMIs, and ≥30% intronic reads. We used spatial positioning to remove multiplets, where only nuclei with exactly one DBSCAN cluster of spatial barcodes were kept, and nuclei with no cluster (unpositioned) or with two or more clusters (spatial multiplets) were discarded. To exclude spatial outliers, we clustered nuclear coordinates within each section using DBSCAN (sample-specific eps = 350-600 µm, minPts = 100-300) and retained the main cluster. After annotation, we excluded clusters flagged as multiplets or low-quality B cell, endothelial, or fibroblast populations. We also excluded malignant cells with low inferred copy-number burden or whose strongest internal program reflected ambient immune or stromal RNA (see Malignant cell identification and Malignant cell state definition). The final fresh-frozen dataset comprised 209,006 nuclei from 27 sections across 20 tumors and 16 patients. A sample denotes one profiled section (s1–s35). Each spatial analysis was performed within a sample, and regressions included sample as a fixed effect.

#### Visium HD data processing

Visium HD data was processed with Space Ranger v4.0.1 (10x Genomics). Unless stated otherwise, we analyzed Space Ranger segmented cells log-normalized to 10,000 UMIs. Cell types were assigned with RCTD^59^ in full mode with UMI_min = 10, counts_MIN = 10, and CELL_MIN_INSTANCE = 25 (fresh-frozen) or 20 (FFPE). The fresh-frozen reference was the fresh-frozen Slide-tags cohort. The FFPE reference was the FFPE Slide-tags annotation, restricted to the 17,706 genes shared by the Flex and Visium HD probe sets. Each cell was labeled with its highest-weight type.

#### Cell type annotation

We first assigned cells to major cell types (malignant, T/NK, macrophage/DC, B/pDC, plasma, fibroblast, endothelial, and other) using canonical marker genes. We then subclustered each major cell type separately, integrating samples with Harmony and clustering on the integrated dimensions. Clusters were annotated by their marker genes. We used CXCL13 as a marker of tumor reactivity. CD8 T cells in the PD1+CXCL13+ (TCF7+ and TCF7-) and cycling states were classified as tumor-reactive, and the remaining CD8 T cells as bystander.

#### Malignant cell identification

We inferred copy-number alterations separately in each sample, using the non-malignant cells of the same sample as the reference^60^. Each tumor subcluster received a CNV score, the sum of absolute copy-number changes across its predicted CNV regions. We split malignant cells into CNV-high and CNV-low groups with a sample-specific threshold, because the overall level of copy-number change differs between tumors. Only CNV-high cells were used as malignant cells in downstream analyses.

#### Slide-tags versus Visium HD comparison

To compare how well each platform detects expression gradients, we computed the local density of malignant cells around each CD8 T cell with a Gaussian kernel (σ = 50 µm). We then regressed each gene’s expression in CD8 T cells on this density with limma, separately for each platform^61^. We estimated nuclei recovery by comparing the density of positioned Slide-tags nuclei with the density of nuclei segmented in the H&E image of the adjacent Visium HD section of the same block.

#### Spatial hub identification and scoring

To assess spatial co-enrichment of non-malignant cell types, we used a permutation testing framework we described previously^53^. For each center cell type, we calculated the average proportion of cells within a 300 µm radius belonging to each neighbor cell type. To establish a null distribution, we permuted cell type labels within each sample 1,000 times and recomputed these proportions. A z score for each cell type pair was then computed by comparing the observed proportion to the null distribution. We repeated the test at radii from 50 to 1,000 µm and obtained similar results. To define hubs, we clustered cell types by their 300 µm z score profiles with Manhattan distance and Ward.D2 linkage. We then defined six multicellular hubs from the resulting dendrogram. To score each cell for each hub, we compared the observed number of neighbors of each hub cell type within 300 µm with the number expected from the sample’s composition, and averaged these z scores across the hub’s cell types. We also computed a simpler hub proportion score, the fraction of a cell’s non-malignant neighbors within 300 µm that belong to the hub, z-scored across cells. We used this proportion score in all regressions on hub score. For malignant cells, hub density is the Gaussian kernel-weighted average (bandwidth 150 µm) of the hub scores of nearby non-malignant cells. For spatial maps, hub scores were smoothed with a Gaussian kernel (bandwidth 150 µm, cut off at 600 µm) and evaluated at every cell. Because expected neighbor counts come from the composition of each cell’s own sample, these maps show where a hub is concentrated within a section. To compare hub abundance between samples, we also computed the score against the cell type composition of the whole cohort. To test the robustness of the hubs, we repeated the co-enrichment test within each sample separately, and repeated the co-enrichment and clustering with each patient held out, comparing each hub’s composition with that of the best-matching cluster by cosine similarity and the held-out enrichment z scores with those of the full cohort by Pearson correlation.

#### Neighborhood ligand levels

We compiled a panel of diffusible secreted ligands from the CytoSignal database and added several ligands manually^62^. For each cell, we normalized expression to counts per 10,000 and summed each ligand across the cell’s 50 nearest neighbors, a neighborhood size in the range of measured cytokine diffusion distances^22^. We chose the neighborhood size from the distribution of distances between each cell and its Kth nearest neighbor within its sample. Ligands detected in fewer than 2% of neighborhoods were removed. To find ligands associated with each hub, we regressed the hub proportion score on each ligand’s neighborhood level, with sample as a fixed effect.

#### External state program identification

We defined external state programs (ESPs) by consensus non-negative matrix factorization (cNMF) of the neighborhood ligand matrix, using all cells from all samples, including malignant cells^20^. Ligand detection differs between samples for technical reasons such as sequencing depth and tissue quality, and without a correction the programs tend to separate samples rather than neighborhoods. We therefore divided each ligand by the median of its non-zero neighborhood values within each sample before factorization, which substantially reduced the fraction of variance in program usage explained by sample. We then used cNMF to scale each ligand to unit variance without centering, so that highly expressed ligands do not dominate the programs. We used every ligand in the panel rather than selecting highly variable genes, because the panel is already a curated set of secreted ligands. For each number of programs (K) from 3 to 20, we ran 200 replicate factorizations from different random starting points, using the Frobenius loss without regularization. The standard scikit-learn solver was slow at this scale, so we replaced the factorization step with a GPU implementation of the same algorithm (hierarchical alternating least squares) in PyTorch, keeping scikit-learn’s initialization and stopping rule. The two solvers produced the same reconstruction error and program scores. All downstream steps used the unmodified cNMF code. We chose K from the stability and reconstruction error curves, selecting K = 19 because it resolves several broad programs at K = 13 into more specific ones without sacrificing much stability. Each cell’s usage was normalized to sum to 1, so that usage describes the relative contribution of each program to a cell’s neighborhood. Programs are numbered by decreasing total usage. Ligand loadings are the cNMF gene spectra scores. A ligand’s score reflects how much its neighborhood level rises as program usage increases, relative to the ligand’s own variability. We ranked ligands within each program by this score and interpreted each program based on its top loading ligands. To visualize the programs, we embedded ligands by their program loadings with UMAP and colored each ligand by its highest-loading program. We have formalized our process for ESP identification as a computational package called ESPlorer.

#### External state program sender decomposition

To estimate which cell types supply each program’s ligands, we looked at the neighborhoods where each program is most active and asked which neighboring cell types express its ligands. For each program, we took the cells in the top decile of program usage across the cohort and pooled their 50-cell neighborhoods. Within these neighborhoods, we divided the total expression of each ligand among the neighboring cell types, giving each cell type’s share of that ligand. We then summed each cell type’s shares across the program’s ligands, weighted by the program’s ligand loadings, so that the shares of all cell types sum to 1 within each program. Malignant cells were split by identity class, and non-malignant cells were kept at the cell state level. We used these estimates to group programs as immune-, stroma-, or tumor-associated, and this grouping orders the programs in every ESP heatmap.

#### External state program spatial coverage

To measure how much tissue area each program occupies, we averaged program usage in 300 µm bins and called bins above the program’s 90th percentile high. High bins within 600 µm of each other were merged into regions. For each sample, we counted the distinct regions and the percentage of tissue they covered. To map programs in individual samples, we computed the usage-weighted Gaussian kernel density of each program (bandwidth 110 µm) and cropped it to the tissue outline.

#### External state program variation beyond cell type labels

To test whether each program’s spatial pattern could be explained by cell type composition alone, we compared the real program maps with maps built from shuffled data, in which a cell’s ligand expression depends only on its cell type. Within each sample, we gave each cell’s ligand expression profile to another, randomly chosen cell with the same cell type label. This keeps every cell’s position and label, and therefore the cell type composition of every neighborhood, unchanged. What it removes is any spatial pattern in ligand expression beyond what each cell’s type predicts, such as cells of one type expressing more of a ligand in one region of the tumor than in another. We shuffled at two label resolutions, broad cell lineages and fine cell states (with malignant cells split by identity class), with 20 shuffles at each. The shuffled data was processed exactly like the real data. We summed each ligand over each cell’s 50 nearest neighbors, applied the same per-sample normalization, and refit program usage onto the fixed 19 programs by non-negative least squares. Without shuffling, this procedure reproduces the original program usages exactly, so any difference between real and shuffled maps comes from the shuffle itself. To measure spatial structure, we divided each sample into 100 µm tiles, averaged program usage within each tile, and computed the variance of these tile averages, pooled across samples. The fraction of spatial variance not explained by cell type is 1 – (mean shuffled variance / observed variance). A value near zero means the shuffled maps are as structured as the real one, so cell type composition can account for the program’s pattern. We interpret a positive value to mean the real map has spatial structure that cell type composition alone does not produce. To estimate the spread expected from shuffling alone, we treated each shuffle in turn as the real data and compared it with the remaining shuffles.

#### Chemokine signaling networks of external state programs

To compare chemokines across programs, we z-scored each chemokine’s loadings across programs and assigned each chemokine to its highest-loading program. We tested whether chemokines are distributed unevenly across programs with a chi-square test against a permutation null of randomly drawn panel ligands, and tested each program’s top 20 ligands for chemokine enrichment with Fisher’s exact test. To test whether chemokines that share a receptor load on the same program, we permuted program assignments among chemokines. The immune cell types each chemokine recruits were assigned from its cognate receptors reported in the literature. We considered a receptor detected in a cell type in our data if it was found in at least 1% of that cell type’s nuclei and at no less than 1.5 times its detection rate across the dataset.

For each hub, we built a chemokine signaling network diagram for ESPs enriched in that hub, using the chemokines whose highest loading is on that program. The width of each sender-to-chemokine edge shows how highly that cell type expresses the chemokine, and the width of each receptor-to-receiver edge shows how highly that cell type expresses the receptor. To set these widths, we computed the mean log-normalized expression of each chemokine and receptor in every cell state across the cohort and scaled it from 0 to 1 across cell states, so that the cell state with the highest expression of a gene has the widest edge. Because widths are scaled separately for each gene, they compare cell types for the same gene but not different genes with each other. Edges with no expression are not drawn, and the chemokine-to-receptor edges, drawn as dotted lines, mark known ligand-receptor pairs rather than measured expression. Receptors were assigned from CellPhoneDB ligand-receptor pairs^63^.

#### Regression models for spatial and state associations

Most associations in this study were tested with the following regression framework, in which a cell-level outcome is modeled on a single cell-level predictor at a time with sample as a fixed effect, so that each association reflects differences between cells within the same sample rather than differences between samples. Neighborhood ligand levels and local cell type densities were log-transformed, and continuous variables were z-scored across the cells of each analysis. We used linear regression to relate ESP usage to hub scores, cell state labels, T cell exhaustion and stem-like scores, macrophage state signatures, malignant program scores, and T cell exclusion hub density; neighborhood ligand levels to hub scores and malignant cell de-differentiation; hub density to malignant program scores, gene expression, and the neural crest trajectory; local cell type densities to hub scores, fibroblast ligand response scores, and malignant MHC class I and II scores; and cytokine response scores to macrophage state signatures. For cell state labels, the outcome was a 0/1 indicator of state membership, fit as a linear probability model, and group comparisons, such as hub scores of tumor-reactive versus bystander CD8 T cells, used the group label as the predictor. When the outcome was membership in one of two groups and the predictor was a neighborhood feature, as for tumor-reactive versus bystander CD8 T cells by neighborhood ligand and SPP1+ versus GPNMB+ macrophages by local cell type density, we used logistic regression with the same design and report the change in log-odds per standard deviation of the predictor. For linear models, we primarily report the partial correlation, the correlation between outcome and predictor after removing differences between samples. P values were corrected by Benjamini-Hochberg within each analysis (FDR < 0.05).

#### T cell receptor clonotype calling and enrichment analyses

TCR sequences from the TCR-enriched library of s16 were called with MiXCR from the first 500 million read pairs, using the 10x single-cell VDJ preset with the cell barcode whitelist of the GEM-X 5’ chemistry^64^. We used MiXCR rather than Cell Ranger vdj because it recovered more cells with a TRB chain, and the two tools called the same TRB sequence for nearly all cells called by both. Each cell was assigned its TRB chain with the most UMIs. All assembled TRB chains were considered, and TRB calls in cells other than T and NK cells were discarded as ambient. Clonotypes were defined by TRB CDR3 amino acid sequence, and clonotypes found in more than one cell were considered expanded. To relate clonotypes to cell states, we connected CD8 T cell states that share expanded clonotypes, weighting each connection by the number of shared clonotypes. To test whether clonotypes cluster in space, we compared the mean distance between tumor-reactive CD8 T cells sharing a clonotype with a null distribution from 2,000 permutations of clonotype labels. Each CD8 T cell was assigned to the hub with its highest hub enrichment score. We compared the fraction of TRB+ CD8 T cells belonging to expanded clonotypes between hubs with a χ2 test, and local CD8 T cell density (Gaussian kernel, bandwidth 300 µm) between hubs with a Kruskal-Wallis test.

#### Exhaustion and stem-like signature T cell analysis

We scored tumor-reactive CD8 T cells for exhaustion (CTLA4, PDCD1, LAG3, TIGIT, HAVCR2, TNFRSF9, BTLA) and stem-like (TCF7, SLAMF6, CXCR5, ID3, BACH2, MYB, IL7R, XCL1, XCL2, TNFRSF25, CCR7) signatures with *AddModuleScore*. Each score was regressed on each ESP, with sample as a fixed effect.

#### Macrophage butterfly plot

Macrophage state signatures were the 100 most upregulated genes in each of the eight macrophage states relative to all other macrophages and were scored with *AddModuleScore* from Seurat. In line with the butterfly plot of Neftel et al. (2019), the vertical axis separates SPP1+ and CXCL10+ from GPNMB+ and SIGLEC10+ macrophages (difference between the maximum scores of each pair), and the horizontal axis separates the two states within each pair, both on a signed log2 scale^65^.

#### Cytokine response signatures analysis

Cytokine response signatures were taken from the Immune Dictionary, a compendium of in vivo responses of mouse immune cell types to individual cytokines^28^. Mouse genes were converted to human symbols with nichenetr^66^. For macrophages, the response signature of each cytokine was defined as all genes with average log2 fold change > 0 and FDR < 0.05 versus PBS that were detected in our data, and cytokines with fewer than five such genes were dropped. Macrophages were scored for each signature with *AddModuleScore*, and macrophage state signatures were related to cytokine response scores as described under Regression models for spatial and state associations. To relate IL18 signaling to hubs, we computed the partial correlation, given sample, of each hub proportion score with the IL18 response score and with the neighborhood level of IL18BP across macrophages. For spatial maps, the IL18 response score of macrophages and IL18BP expression of all cells were smoothed with a Gaussian kernel (bandwidth 220 µm). We also computed the share of all IL18BP UMIs in the cohort contributed by each broad cell type.

#### Differential gene expression

Differential expression between macrophage states used Seurat *FindMarkers* with the Wilcoxon rank-sum test on log-normalized expression, testing genes detected in at least 10% of cells in either group with no fold-change pre-filter. Genes with Bonferroni-adjusted p < 0.05 and |log2 fold change| ≥ 0.25 were called differentially expressed. Tumor-reactive and bystander CD8 T cells were compared with the same test and thresholds, among genes detected in at least 5% of CD8 T cells. Malignant program groups were compared with the same Wilcoxon test, among genes detected in at least 10% of cells in either group and in samples containing at least 20 cells of each group, with the same thresholds. Cells were assigned to programs by their highest z-scored program score.

#### Differential neighborhood cell type density analysis

We computed the local density of each cell state around every cell with a Gaussian kernel (bandwidth 150 µm, cut off at 600 µm, excluding the cell itself). Density was the kernel-weighted number of cells of that state per unit area, which we converted to cells per mm² and log-transformed (log(1 + x)) before modeling. To compare the neighborhoods of SPP1+ and GPNMB+ macrophages, we used logistic regression of macrophage state on the density of each cell state, with sample as a fixed effect. To relate macrophage states to tumor-reactive CD8 T cells inside the tumor, we used cells within 50 µm of a malignant cell and regressed the density of tumor-reactive CD8 T cells on the density of each macrophage state, adjusting for malignant and non-malignant cell density and sample.

#### Radial malignant density analysis

To examine how hub cell types are arranged around tumor, we selected a malignant-dense region of an FFPE section, binned its cells into concentric 125 µm rings around the region’s center, and computed the fraction of SPP1+ macrophages, GPNMB+ macrophages, and POSTN+ fibroblasts in each ring, with Wilson 95% confidence intervals. The local malignant cell fraction is the ratio of the Gaussian kernel densities (bandwidth 150 µm) of malignant cells and of all cells. The H&E-stained section of the same block was registered to the Slide-tags coordinates by aligning tissue masks, with a similarity search followed by affine refinement.

#### Distance from macrophages to malignant cells

For each SPP1+ and GPNMB+ macrophage in the FFPE Slide-tags and Visium HD sections, we computed the distance to the nearest malignant cell and compared the two states with a Wilcoxon rank-sum test.

#### Fibroblast ligand perturbation analysis

Flex libraries were processed with Cell Ranger multi and demultiplexed by probe barcode, which identifies the treatment of each cell. We removed cells with fewer than 1,000 genes, fewer than 2,000 UMIs, or more than 25% mitochondrial UMIs. After log-normalization, principal component analysis, and clustering, we labeled clusters using fibroblast marker genes (such as DCN, LUM, and PDGFRB) and melanocytic marker genes (such as MLANA, PMEL, and SOX10). The primary culture also contained melanoma cells carried over from the tumor. We kept only fibroblast clusters for the response analyses and removed low-depth and doublet-like clusters. We then compared each ligand with the pooled PBS wells in fibroblasts using the Wilcoxon test in presto, with Benjamini-Hochberg correction, and called genes with FDR < 0.05 and |log2 fold change| ≥ 0.25 differentially expressed. We compared treatments by the cosine similarity of their genome-wide log2 fold changes. To test which ligands induce the POSTN+ fibroblast state, we scored treated fibroblasts with UCell for a signature of the 50 genes most specific to POSTN+ fibroblasts in the Slide-tags cohort, and measured induction as Cohen’s d relative to PBS, with significance by a two-sided Wilcoxon test^67^. To ask whether these responses are visible in tumors, we defined each ligand’s response signature as the genes up-regulated relative to PBS and scored all Slide-tags fibroblasts with UCell. In POSTN+ fibroblasts, we related the IFN-γ and TGF-β1 response scores to the local density of each cell state, as described above.

#### Malignant cell state definition

We identified malignant cell programs with Hotspot, which finds groups of genes whose expression is correlated across neighboring cells in a latent space^19^. To define each cell’s neighbors, we first learned a latent space integrated across patients with scVI, using the most variable genes selected within each sample and patient as the batch covariate, so that programs reflect cell states shared across patients rather than patient identity^68^. Hotspot was run on raw counts with its depth-adjusted negative binomial model and a 50-nearest-neighbor graph in this latent space. Genes with significant autocorrelation (FDR < 0.1) were clustered by their pairwise local correlations into modules, with a minimum module size of 30 genes. Module scores were computed with Hotspot and z-scored across cells.

Three modules reflected ambient transcripts from neighboring non-malignant cells (immune, myeloid, and stromal genes such as PTPRC, CD163, and COL5A3). We excluded these modules and removed from the malignant compartment the cells whose highest-scoring program was one of them. The remaining programs were grouped by their top genes and their correlation with published signatures into melanocytic, neural crest-like/transitory, undifferentiated, cell cycle, and interferon-stimulated classes. Each malignant cell was assigned the identity of its highest-scoring program, either among the melanocytic, neural crest-like/transitory, and undifferentiated programs (three-class labels) or among all programs (five-class labels). To relate programs to published signatures, we scored malignant cells with *AddModuleScore* for the seven Tsoi differentiation signatures, Hallmark interferon-γ response, Hallmark G2M checkpoint, the hypoxia meta-program of Gavish et al. (2023), and compact sets of classical MHC class I and class II genes, and computed the Pearson correlation between each signature score and each program score across malignant cells^17,36^. The proportion of malignant cells in each five-class identity was computed per sample. To measure co-variation between programs, we standardized each program score, removed its mean within each sample, and computed Pearson correlations between programs across malignant cells.

#### MHC-I antigen presentation in the absence of T cells

To test whether malignant states differ in antigen presentation independent of nearby T cells, we scored malignant cells by the mean log-normalized expression of MHC class I pathway genes (HLA-A, HLA-B, HLA-C, B2M, TAP1, TAP2, TAPBP, PSMB8, PSMB9, NLRC5) and kept only cells with no T cell within 200 µm. We compared scores between identity classes with sample as a fixed effect. To relate antigen presentation to nearby cell types, we scored malignant cells for the classical MHC class I and class II gene sets with *AddModuleScore* and related each score to the local density of each cell type, separately within melanocytic, neural crest-like, and undifferentiated cells.

#### Neural crest de-differentiation trajectory

To place neural crest-like/transitory malignant cells along a de-differentiation axis, we scored each cell with *AUCell* for two published signatures, transitory-melanocytic and undifferentiated-neural crest-like^36,69^. The two scores are inversely related, so we fit a smooth curve through them. We binned cells by their transitory-melanocytic score, took the median undifferentiated-neural crest-like score in each bin, required the curve to decrease monotonically, and smoothed it with a cubic smoothing spline. Each cell was then projected onto its nearest point on the curve, and its position along the curve was scaled to give a trajectory score from 0 (transitory-melanocytic end) to 1 (undifferentiated-neural crest-like end). To show how gene expression changes along the trajectory, we split cells into ten equal-sized groups by trajectory score and plotted the mean expression of melanocytic and neural crest genes in each group, z-scored across groups. We also computed, for each cell whose highest-scoring program was m5, m6, m11, or m12, the fraction of cells within 300 µm that are CXCL13+ CD8 T cells, SPP1+ macrophages, or POSTN+ fibroblasts, and smoothed these fractions along the trajectory score with a cubic smoothing spline.

#### Malignant cell de-differentiation and neighborhood ligands

To identify neighborhood ligands associated with malignant cell de-differentiation, we gave every malignant cell a de-differentiation score relative to other malignant cells in the same sample. Within each patient, we correlated each variable gene with the patient’s position along the Tsoi differentiation axis and kept genes whose correlation had the same sign in at least 80% of patients. The 75 genes with the most positive and the 75 with the most negative average correlation formed the up and down sets. After z-scoring each gene’s expression within each sample, the de-differentiation score is the mean of the up set minus the mean of the down set. We related this score to each neighborhood ligand across all malignant cells, as described under Regression models for spatial and state associations.

#### Bulk RNA-seq analysis

For the POSTN experiment, read 2 was trimmed with cutadapt v5.1, aligned with STAR v2.7.11b to GRCh38 (GENCODE v39), and counted with featureCounts^70,71^. Differential expression between POSTN and PBS at 24 h (n = 3 per condition) was tested with DESeq2 v1.50.2, and genes with adjusted p < 0.05 and |log2 fold change| ≥ 0.25 were called differentially expressed^72^. The Tsoi et al. (2018) neural crest-like signature and a core Hippo pathway gene set (YAP1, WWTR1, TEAD1-4, LATS1, LATS2, NF2, SAV1, MOB1A, AMOT, TJP1) were scored as the mean z-scored variance-stabilized expression and compared between POSTN and PBS with Welch’s t test^36^.

#### Melanoma Discovery Environment

The Melanoma Discovery Environment is a repository containing independent datasets, analysis skills, and a launcher that runs AI agent-driven biological investigations. The central data module is the fresh-frozen Slide-tags dataset described here. We provide it as a Seurat object with gene expression, the 50-neighbor ligand matrix (228 ligands), the cell state density matrix, the ESP usages, and the malignant program scores. Accompanying files contain the 40 cell states, the six hub scores and the hub density at malignant cells, the 19 ESPs and their loadings, the 21 Hotspot programs and identity labels, the Tsoi signature scores, the neural crest trajectory, the tumor-reactive and bystander CD8 T cell groups, and marker genes within each lineage. A further 56 data modules give agents access to external resources. Each module has a context card with expert explanations of what can be learned from each dataset and what common missteps to be cautious of, alongside a command-line interface that an agent can call, and a manifest that records the status, access route, coverage, limitations, and provenance of the resource. The external resources include human genetics (FinnGen, GTEx, TCGA germline), primary literature (PubMed, Europe PMC full text, Paperclip^73^, and curated melanoma, fibroblast, and T cell studies), signaling and regulatory databases (ConnectomeDB, OmniPath, BioGRID, UniProt, transcription factor and ENCODE resources), single-cell atlases (CELLxGENE and melanoma, fibroblast, and myeloid atlases), Perturb-seq studies (PerturbFate, Perturb-CITE-seq, Tahoe-100M, and T cell, myeloid, and fibroblast screens), tumor cohorts and cell lines (TCGA, cBioPortal, MetMap), cytokine response dictionaries (the mouse Immune Dictionary and a human PBMC dictionary), and CRISPR screens (DepMap and T cell, myeloid, and tumor-intrinsic immune-evasion screens). Additionally, analysis skills allow agents to run analyses in a disciplined, reproducible manner.

Each investigation starts from a human prompt, which states our observations and the focused biological question or hypothesis. The launcher then starts a fresh Claude Code or Codex session with memory disabled, and agents sandboxed so they cannot read previous investigations. We instruct agents to survey the module inventory before choosing sources and to log each substantive module query as a node in an evidence graph (module, action, outcome, observation, decision). Agents are also asked to tag each claim as data-derived, literature-derived, or hypothesis, to treat an absent hit as inconclusive rather than negative, and to follow the functional partners of a focal gene (receptors and downstream signaling) across modules. We found it helpful to prompt agents to ask what they would expect to observe in an independent dataset if the working hypothesis were true. This encouraged them to follow up on ambiguous statistical results before deciding whether the evidence supported, weakened, or left the hypothesis unresolved.

The POSTN investigation (Figure 7C-E) came from a first campaign of 20 agents run in parallel. Each agent was assigned one of the top ligands associated with de-differentiation and asked whether it could drive melanoma de-differentiation. We ran this campaign with the Codex CLI (v0.155.1) using gpt-5.6-sol at high reasoning effort. The POSTN agent ran for 51 min and made 62 command executions and 4 web searches. The evidence chain in Figure 7C is drawn from the main lane of its evidence graph. The routes in Figure S13A come from a second campaign on the top 15 ligands, which we ran with Codex CLI (v0.162.1) using gpt-6-astra at high reasoning effort. Each ligand was assigned to a separate agent, with up to eight agents running at a time. These agents ran for 21-49 min each (median 34 min) and made 37-118 command executions (median 65) and 6-20 web searches (median 15). Each route is drawn from the actions the agent recorded in its evidence graph, except for POSTN, where Figure S13A shows the route from the first campaign. After the POSTN ligand treatment experiment, we ran a follow-up investigation with Claude Code (v2.1.333) using claude-opus-5-5 at extra-high reasoning effort. We prompted the agent with our spatial observations on POSTN+ fibroblasts and the result of the POSTN treatment experiment, and asked it to place them in context across datasets. The agent ran for 42 min and made 133 tool calls. Figure S13B shows the published fold changes that the agent retrieved from the independent melanocyte development atlas. The SPP1 investigation (Figure S13E) was run with Claude Code (v2.1.302) using claude-opus-4-8 at extra-high reasoning effort. We prompted the agent with our spatial and in vitro SPP1 observations and asked it to place them in context across datasets. The agent ran for 25 min and made 82 tool calls. We previously published a conference abstract on this study. To limit the agents’ knowledge of this study to what we provided directly, the launcher for each investigation prevented agents from searching for, opening, or using this abstract. A search of the recorded tool calls of these investigations found the abstract was not accessed as evidence towards hypothesis refinement or contextualization.

## SUPPLEMENTARY FIGURES

**Figure S1.**
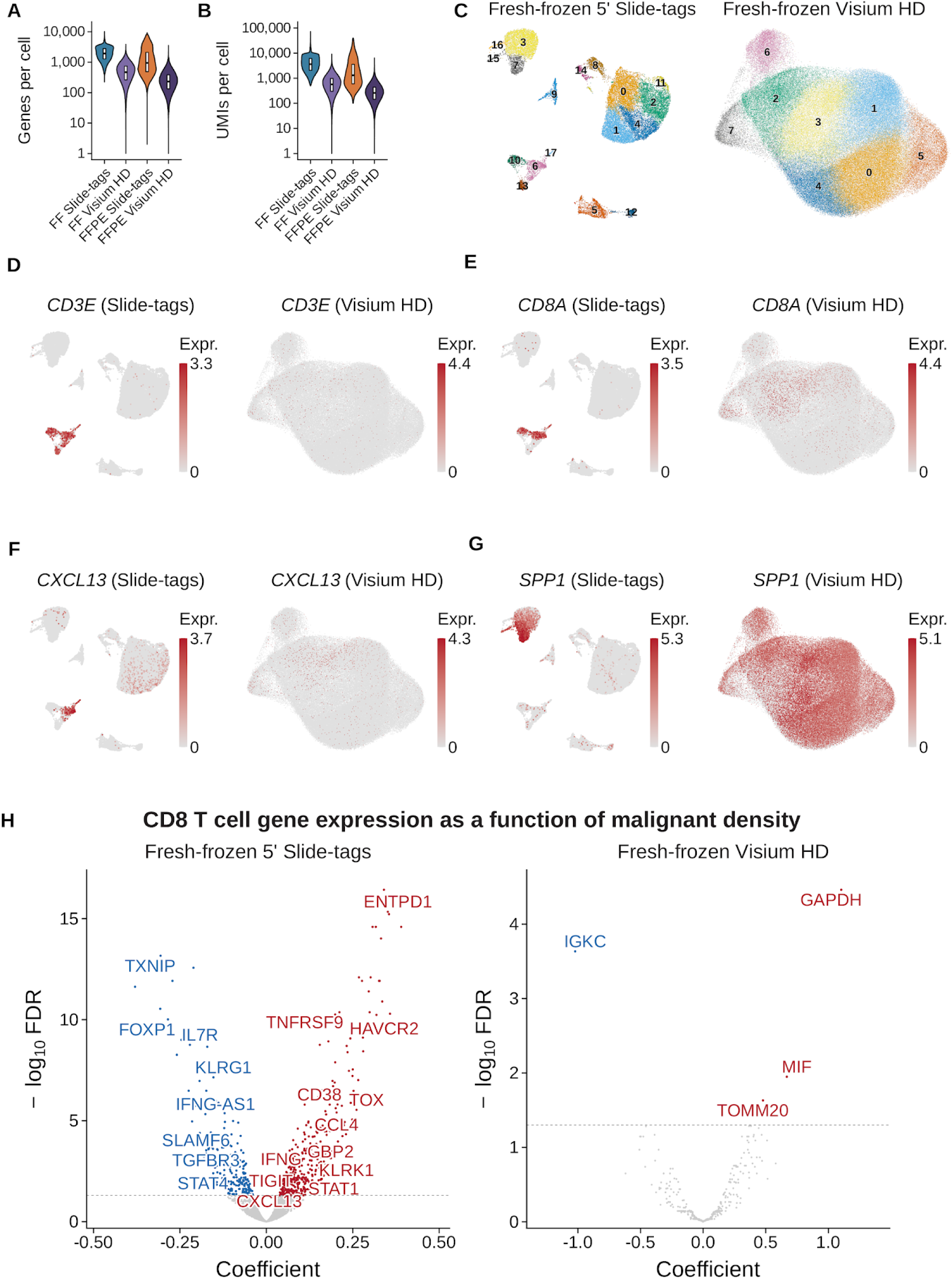
Comparison of Slide-tags and Visium HD. (A and B) Genes (A) and UMIs (B) per cell for fresh-frozen Slide-tags, fresh-frozen Visium HD, FFPE Slide-tags, and FFPE Visium HD, pooled across samples. Visium HD units are segmented cells. Boxes show the median and interquartile range. (C) UMAPs of the same tissue block profiled by fresh-frozen Slide-tags (s16) and Visium HD (s17), clustered separately with the same pipeline. Colors do not correspond between platforms. (D–G) Expression of CD3E (D), CD8A (E), CXCL13 (F), and SPP1 (G) on the UMAPs from (C), Slide-tags (left) and Visium HD (right). Each panel has its own color scale. (H) Genes associated with local malignant cell density in CD8 T cells of the same block, for Slide-tags (left) and Visium HD (right). Red genes increase and blue genes decrease with malignant cell density (Benjamini-Hochberg FDR < 0.05, dashed line).

**Figure S2.**
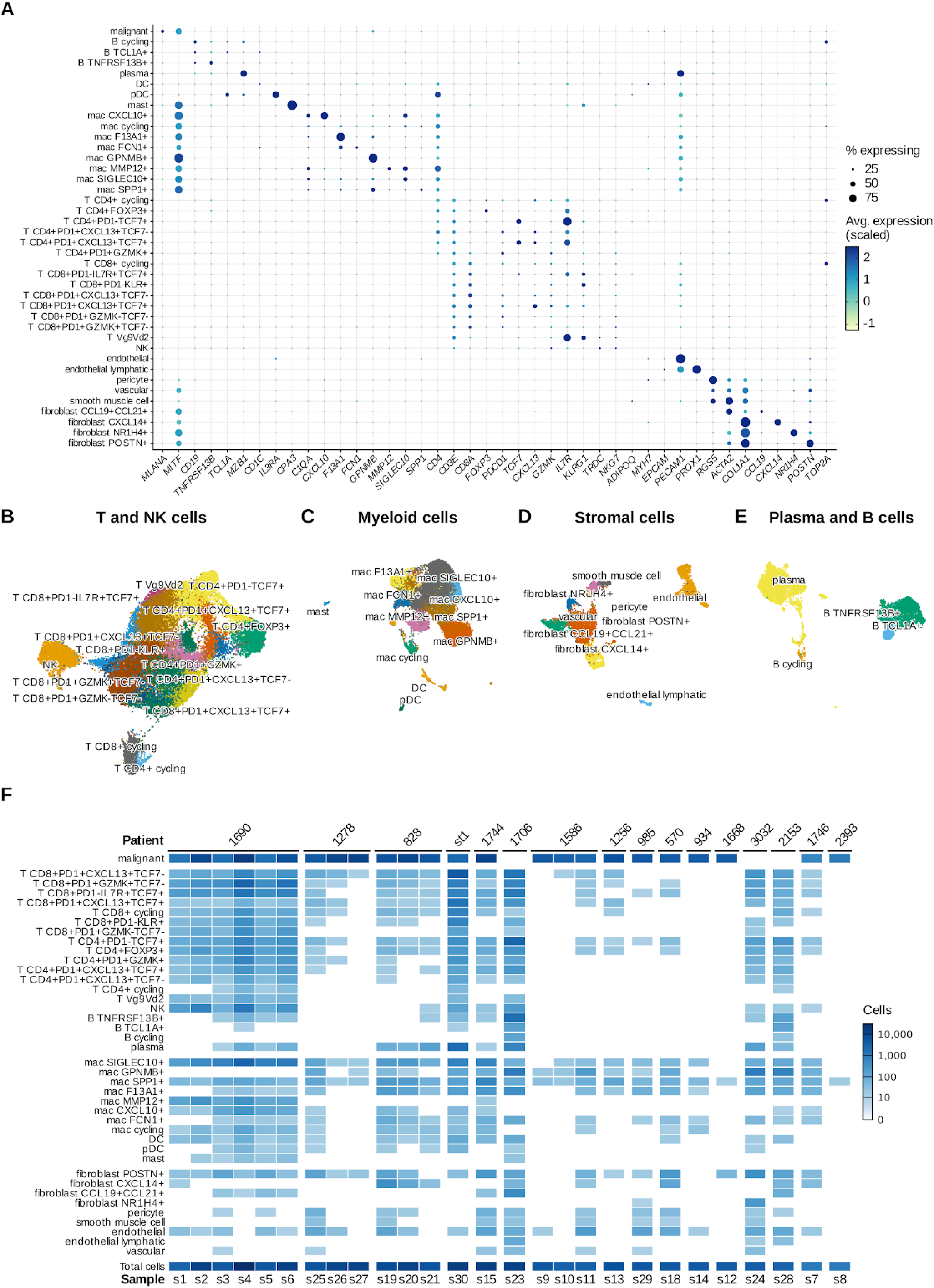
Cell type annotation of the fresh-frozen Slide-tags cohort. (A) Marker gene expression across the annotated cell types and states. Dot size is the percentage of cells expressing the gene, and color is the average expression scaled across cell types. (B–E) UMAPs of T and NK cells (B), myeloid cells (C), stromal cells (D), and plasma and B cells (E), colored by cell type. (F) Number of cells of each cell type in each fresh-frozen Slide-tags sample, grouped by patient. The bottom row gives the total cells per sample, and white tiles have no cells.

**Figure S3.**
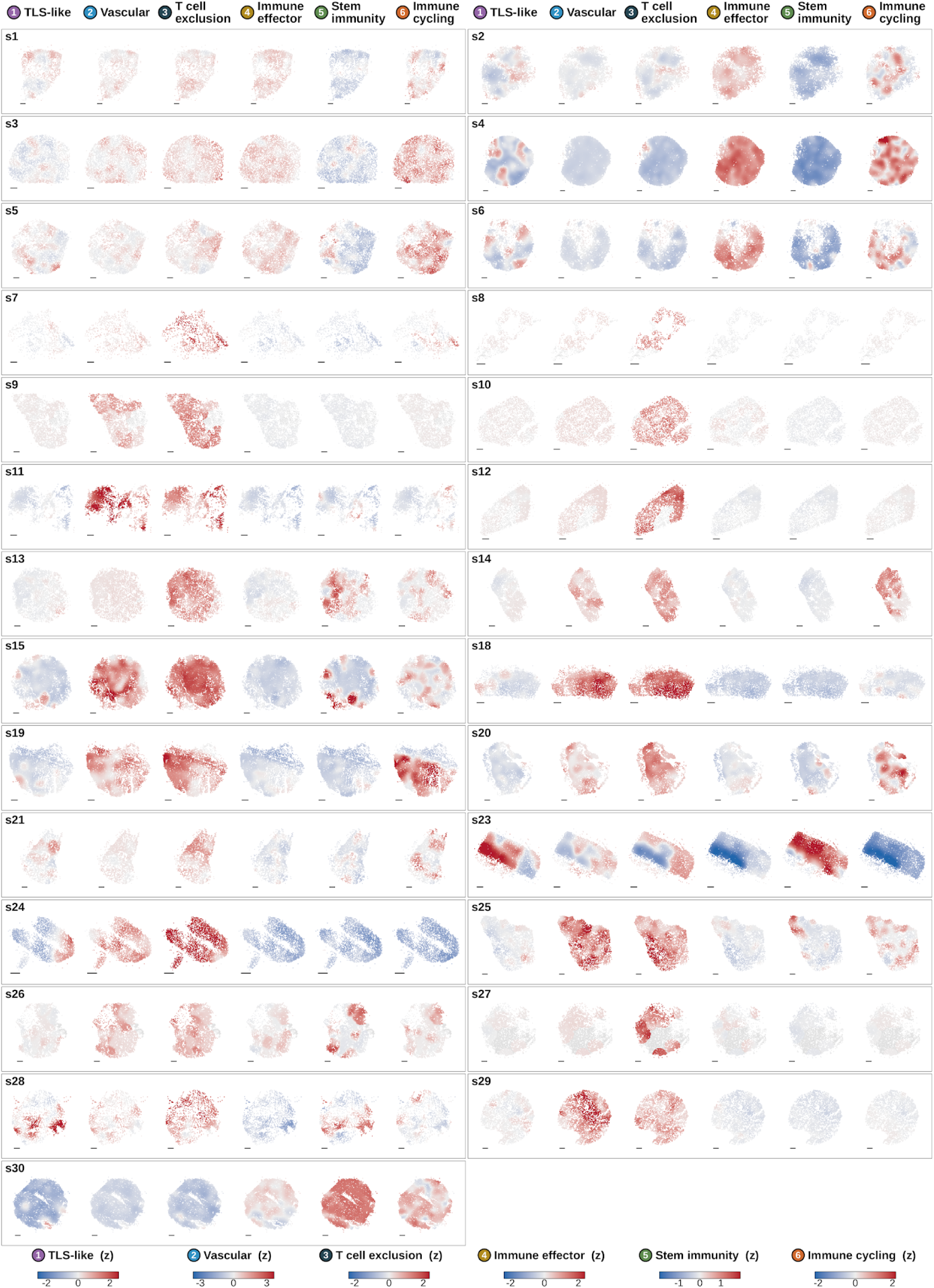
Spatial maps of the six hubs in every fresh-frozen Slide-tags sample. Spatial maps of the six hub scores, laid out as in Figure 1C, for every fresh-frozen Slide-tags sample (one row per sample). Unlike Figure 1C, scores are computed against the cell type composition of the whole cohort, so the maps can be compared between samples, and each hub has one color scale shared by all samples. Unscored cells are gray. Scale bars are 500 µm.

**Figure S4.**
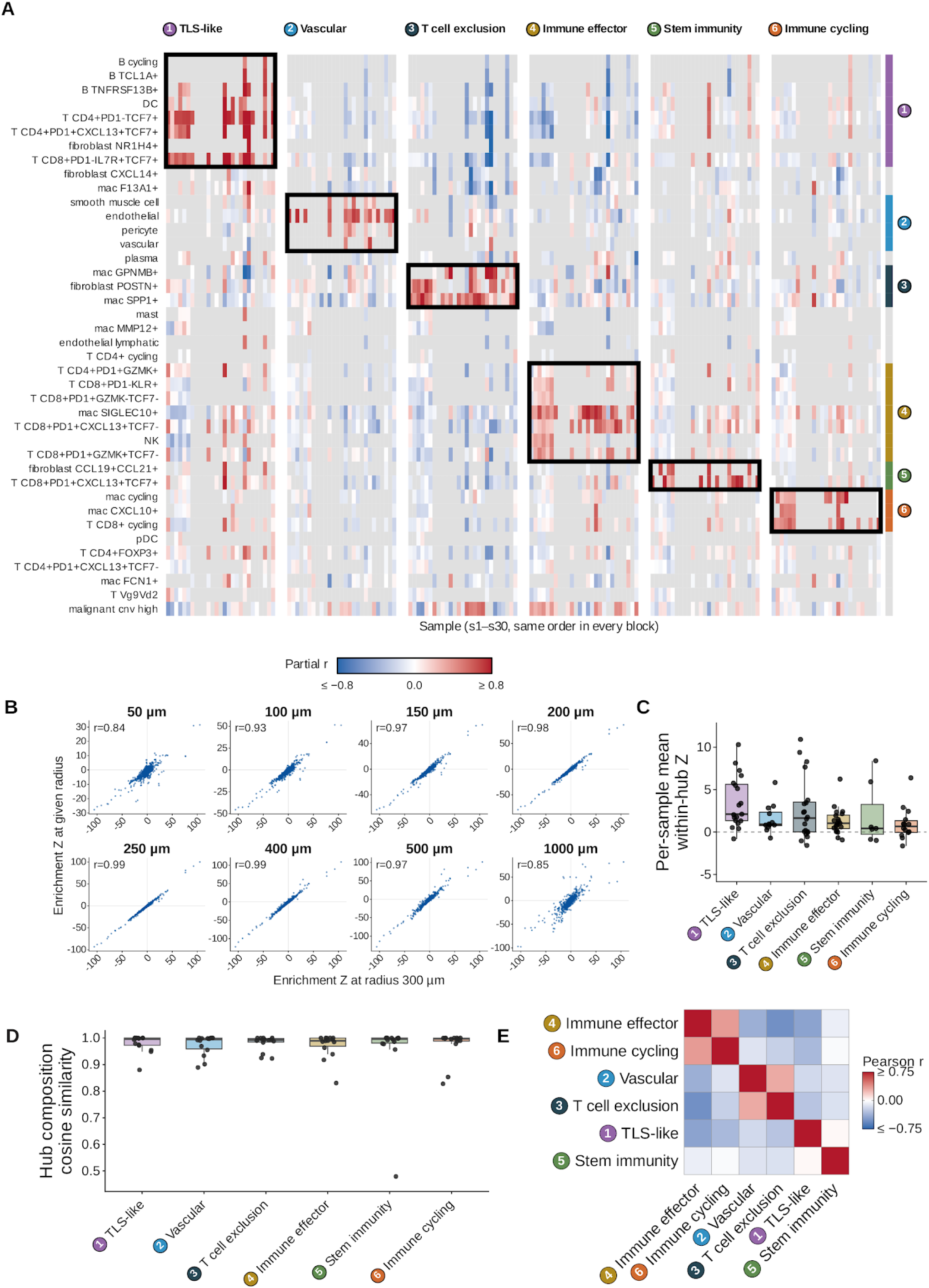
Definition and robustness of multicellular hubs. (A) Co-variation of cell type density with hub proportion score within each sample. Each block is one hub, with samples as columns and cell types as rows. Tile color represents the partial correlation between hub score and the local density of each cell type across the non-malignant cells of that sample. Gray tiles have fewer than 20 cells of that type in that sample. Boxes mark each hub’s member cell types. (B) Robustness of co-enrichment to the neighborhood radius. Each point is the enrichment z-score of one pair of cell types at the given radius versus at 300 µm. r is the Pearson correlation. (C) Reproducibility of the six hubs across samples. Each point is one sample’s mean co-enrichment z-score across the pairs of cell types within a hub. Boxes show the median and interquartile range, and whiskers extend to 1.5× the interquartile range. (D) Stability of hub composition when each patient is held out. Each point is one held-out patient and shows the cosine similarity between a hub’s composition in the full data and that of its best-matching cluster without that patient. Boxes show the median and interquartile range. (E) Pearson correlation between hub proportion scores across non-malignant cells, hierarchically clustered.

**Figure S5.**
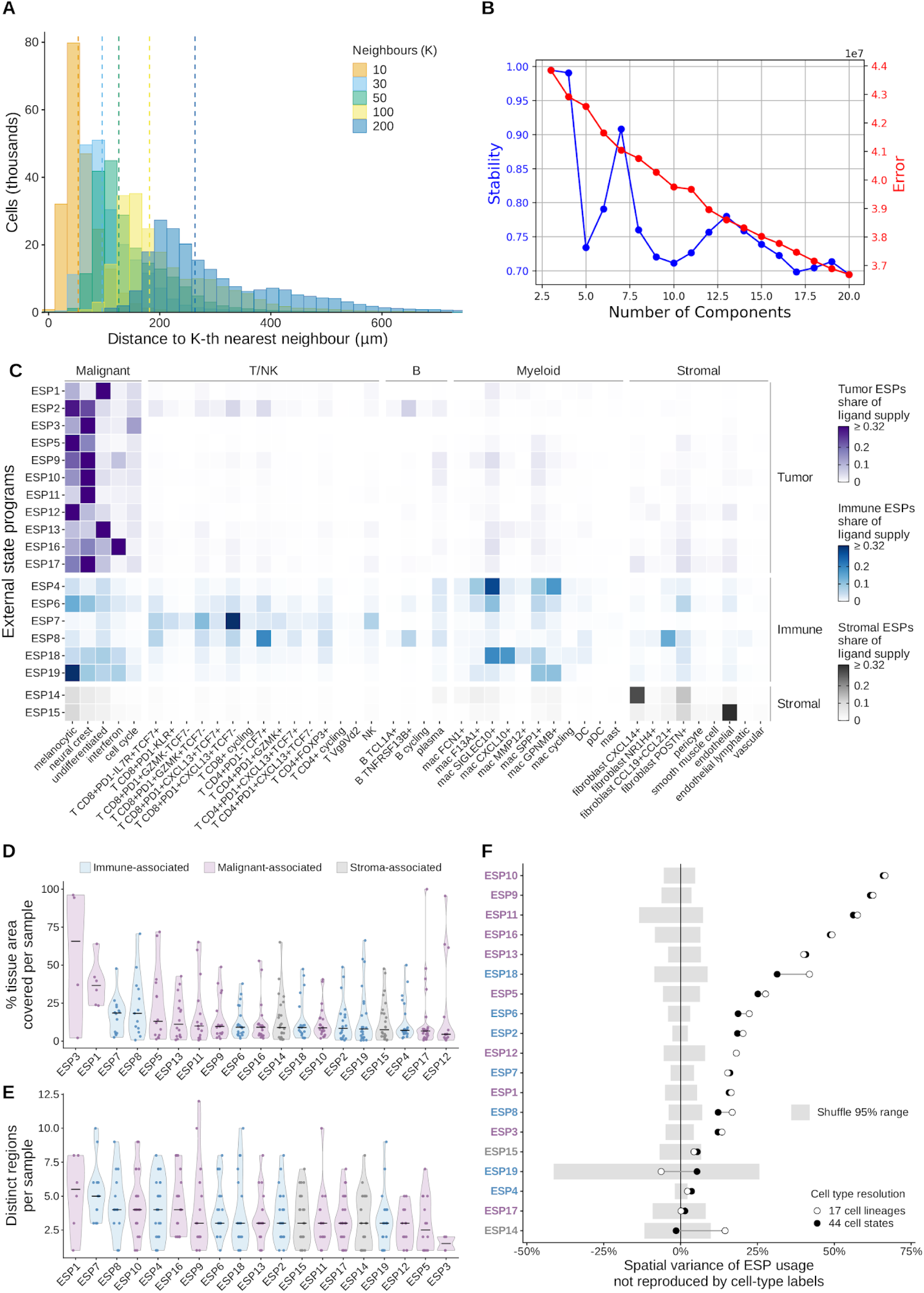
Construction and validation of external state programs. (A) Distribution of each cell’s distance to its K-th nearest spatial neighbor within its Slide-tags sample, for K = 10 to 200. Dashed lines mark the medians. (B) Stability (blue) and reconstruction error (red) of consensus NMF on the neighborhood ligand matrix as a function of the number of programs. K = 19 was selected. (C) Cell types supplying the ligands of each ESP. Color shows the share of each program’s loading-weighted ligand supply contributed by each neighbor cell type, in the neighborhoods of cells with top-decile usage (rows sum to 1). Malignant cells are split by identity class. Color scales are capped at a common value across program compartments. (D and E) Spatial extent of each ESP, shown as the percentage of tissue area covered (D) and the number of distinct regions (E) per sample, for regions of high program usage. Bars show medians and colors show the program compartment. (F) Spatial variation in ESP usage not explained by cell type labels. Points show the fraction of the spatial variance of usage that is not reproduced when ligand expression is shuffled among cells with the same label. Labels are cell lineages for open circles and cell states for filled circles. Gray bars show the 95% range among random shuffles.

**Figure S6.**
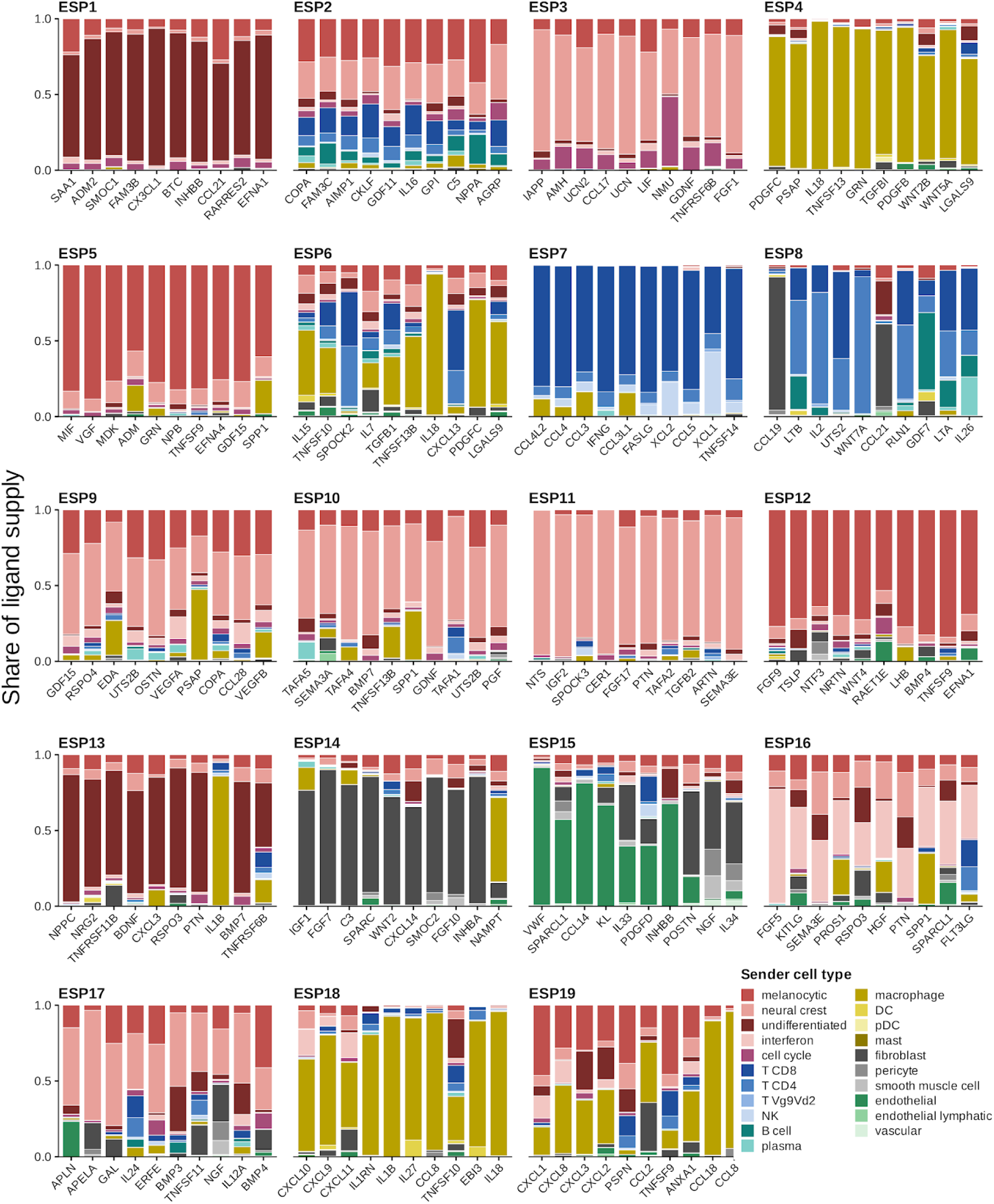
Sender cell types of the ligands of each external state program. For each ESP, the ten top-loading ligands (ranked by loading) and the share of each ligand’s neighborhood supply contributed by each sender cell type, in the neighborhoods of cells with top-decile usage. Malignant cells are split by identity class.

**Figure S7.**
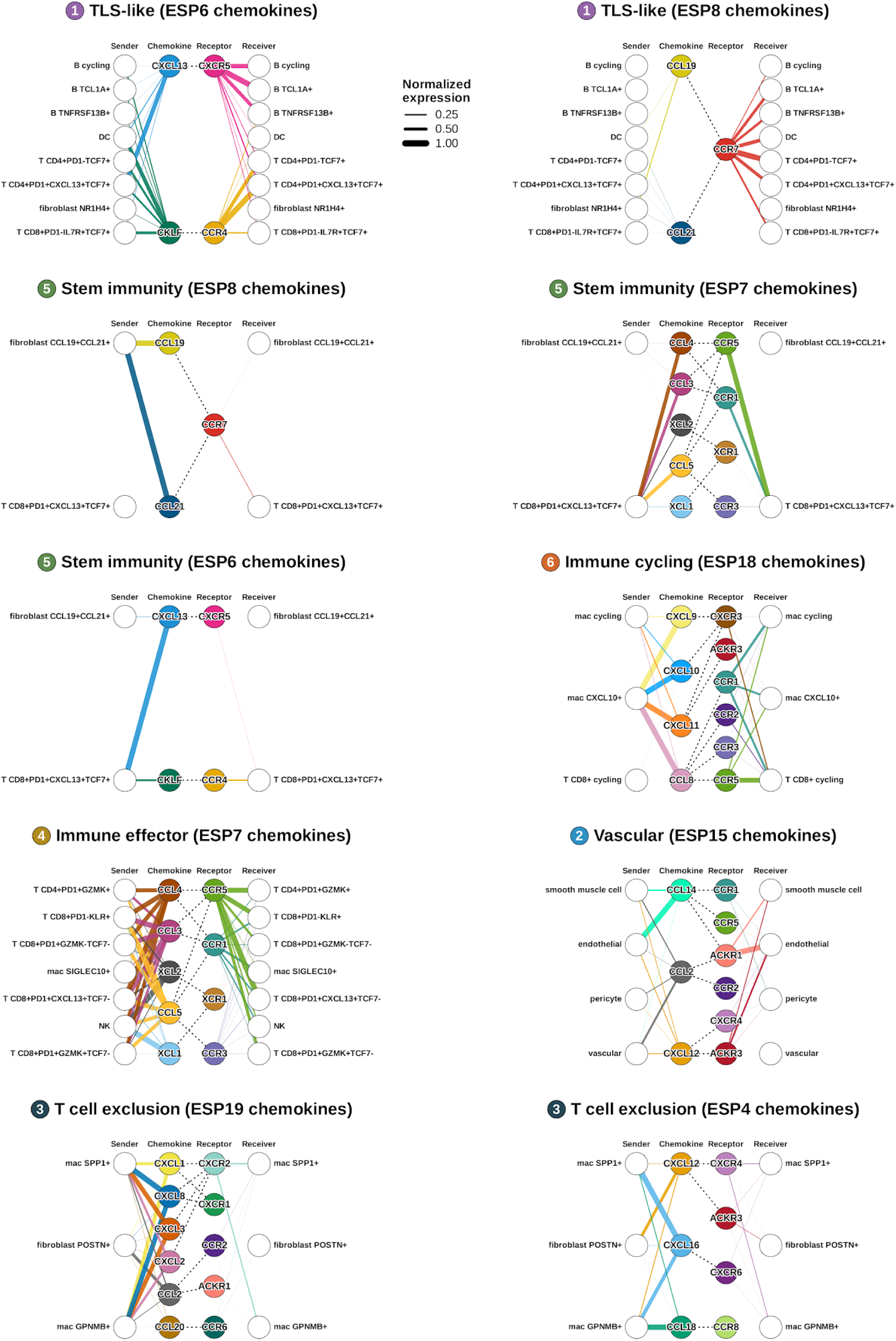
Chemokine signaling networks of the immune hubs. Chemokine signaling through individual ESPs within each hub, drawn as in Figure 2G. Panel titles give the hub and the ESP. Edge width is a normalized mean expression. Dotted lines show known ligand-receptor pairs.

**Figure S8.**
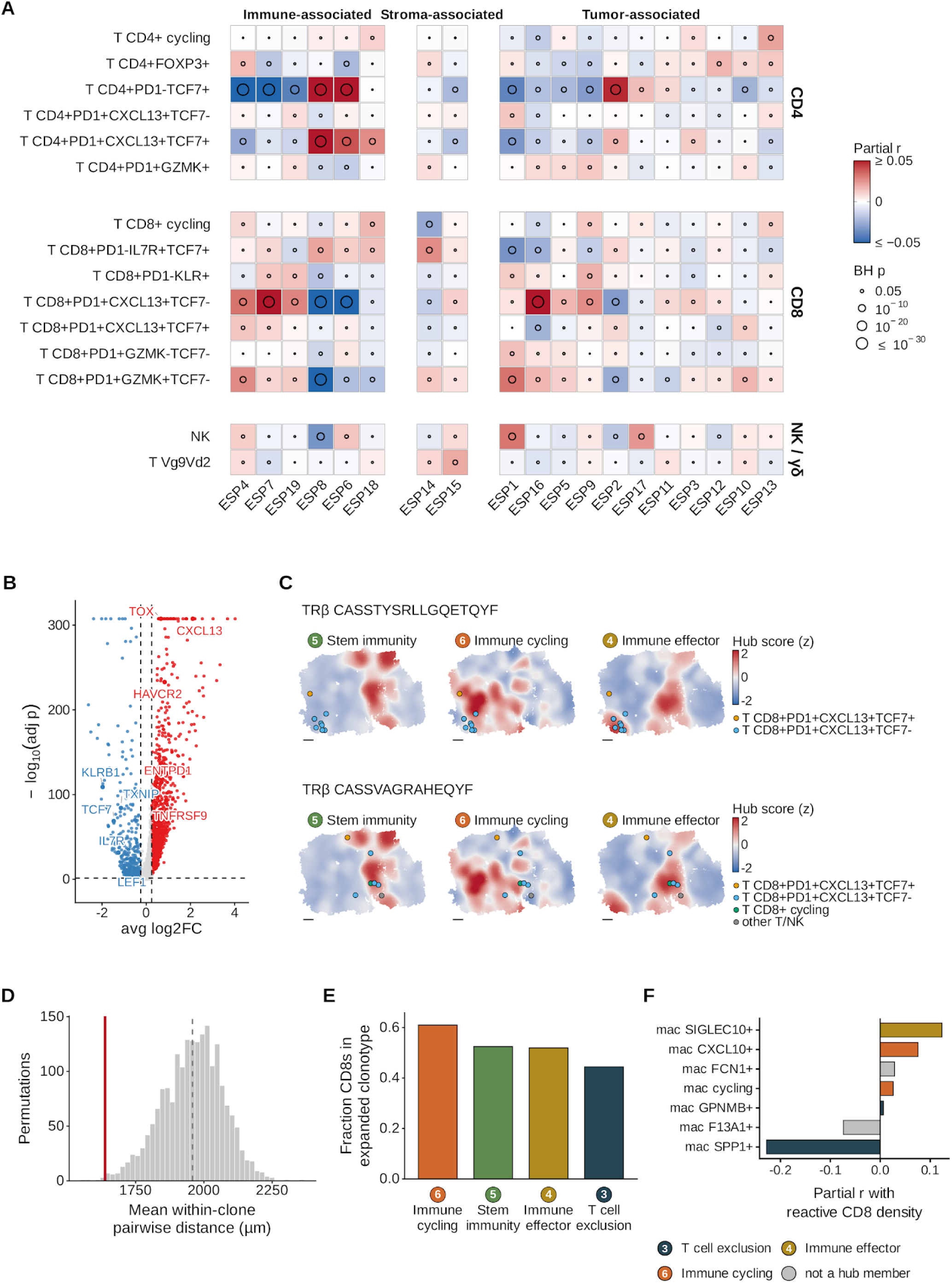
T cell state–ESP associations, tumor-reactive versus bystander CD8 T cells, clonotype examples and clonality, and macrophage neighbors near the tumor. (A) Associations between T and NK cell states and ESPs across T and NK cells. Tile color represents the partial correlation from one-versus-rest linear models of state on ESP neighborhood usage, with sample as a fixed effect. Circle area represents the −log10 Benjamini-Hochberg-adjusted p value. (B) Differential expression between tumor-reactive and bystander CD8 T cells. Red genes are higher in tumor-reactive cells and blue genes are higher in bystander cells (Bonferroni-adjusted p < 0.05 and |log2 fold change| ≥ 0.25, dashed lines). Selected T cell genes are labeled. (C) Two expanded clonotypes in s16, overlaid on the stem-immunity, immune cycling, and immune effector hub scores as in Figure 3E. Clone members are colored by state, and other T and NK cells are gray. Scale bars are 500 µm. (D) Spatial clustering of clonotypes in s16. The distribution shows the mean pairwise distance between cells of the same clonotype under permutation of clonotype labels among TRB+ tumor-reactive CD8 T cells. The dashed line marks the null mean and the red line the observed value. (E) Fraction of TRB+ CD8 T cells in expanded clonotypes, by hub, in s16. (F) Macrophage states associated with tumor-reactive CD8 T cell density near tumor. Partial correlation of each macrophage state’s local density with tumor-reactive CD8 T cell density among cells within 50 µm of a malignant cell, adjusting for malignant and non-malignant cell density, with sample as a fixed effect. States with Benjamini-Hochberg FDR < 0.05 are shown.

**Figure S9.**
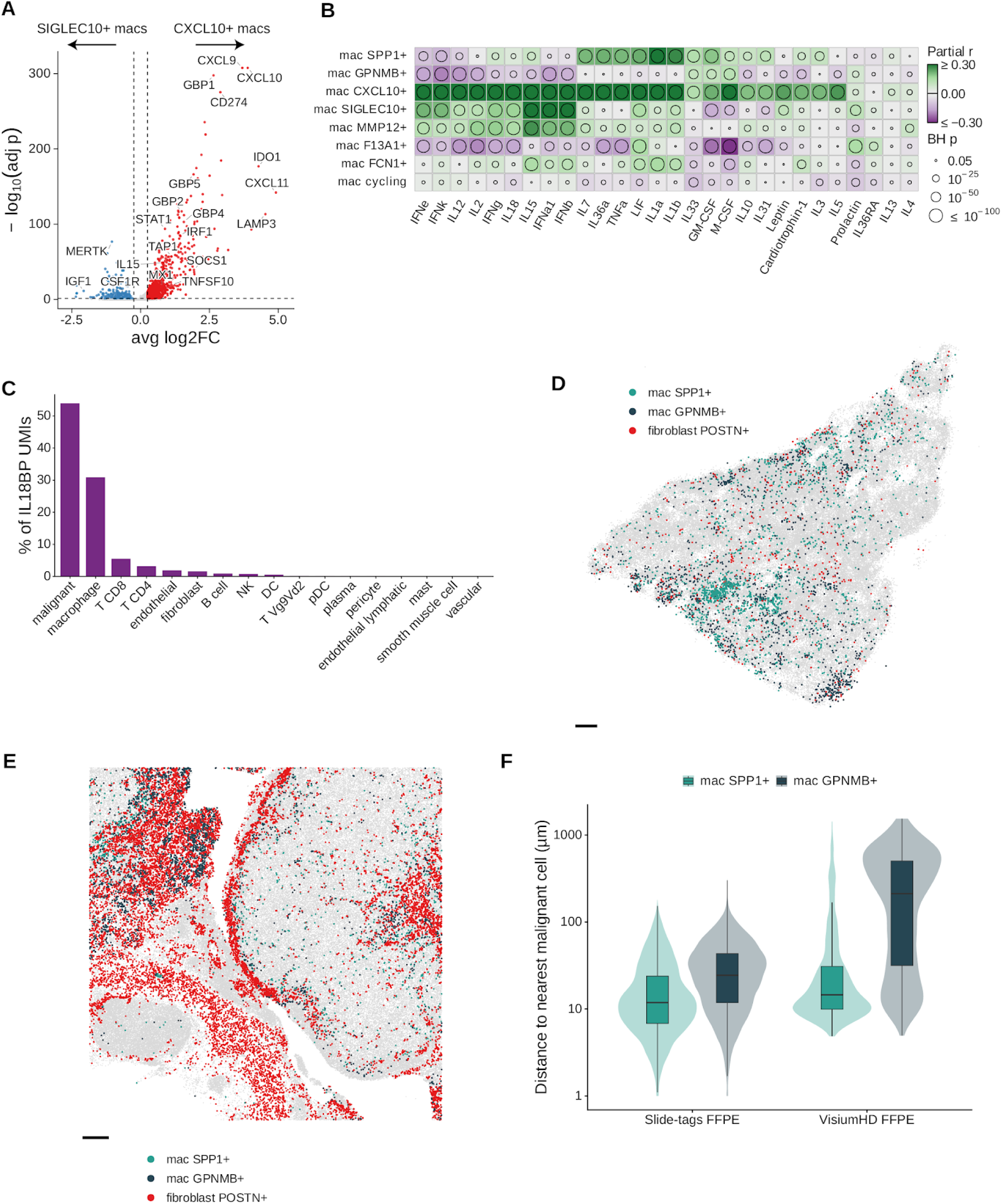
Macrophage state contrasts, IL18BP sources, and the T cell exclusion hub in additional FFPE samples. (A) Differential expression between CXCL10+ and SIGLEC10+ macrophages. Colored genes have Bonferroni-adjusted p < 0.05 and |log2 fold change| ≥ 0.25. (B) Associations between macrophage state signatures and cytokine response signatures (Immune Dictionary) across macrophages. Tile color represents the partial correlation, with sample as a fixed effect. Circle area represents the −log10 Benjamini-Hochberg-adjusted p value. (C) Share of IL18BP UMIs in the fresh-frozen Slide-tags cohort contributed by each cell type. (D) T cell exclusion hub members in the FFPE Slide-tags sample s34, as in Figure 4J. The scale bar is 500 µm. (E) T cell exclusion hub members in the FFPE Visium HD sample s33 (same block as s32), with cell types assigned by RCTD. The scale bar is 500 µm. (F) Distance from each SPP1+ and GPNMB+ macrophage to the nearest malignant cell in the FFPE Slide-tags and FFPE Visium HD samples. Boxes show the median and interquartile range.

**Figure S10.**
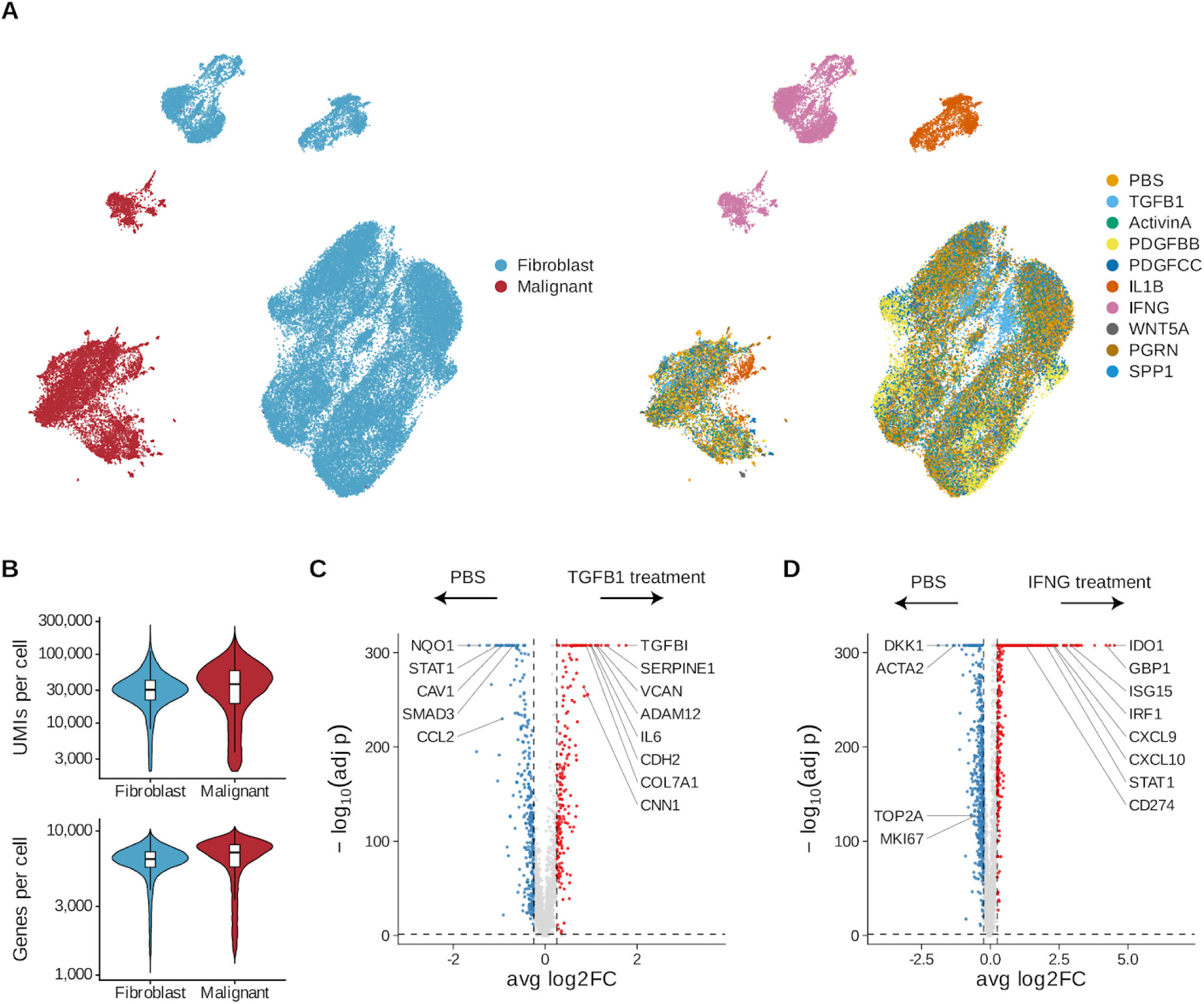
Quality metrics of the fibroblast perturbation experiment. (A) UMAP of all cells in the perturbation experiment, colored by compartment (left, fibroblasts or melanoma cells carried in the primary culture) and by treatment condition (right). (B) UMIs and genes detected per cell by compartment. Boxes show the median and interquartile range. (C and D) As in Figure 5H, for fibroblasts treated with TGF-β1 (C) or IFN-γ (D) versus PBS.

**Figure S11.**
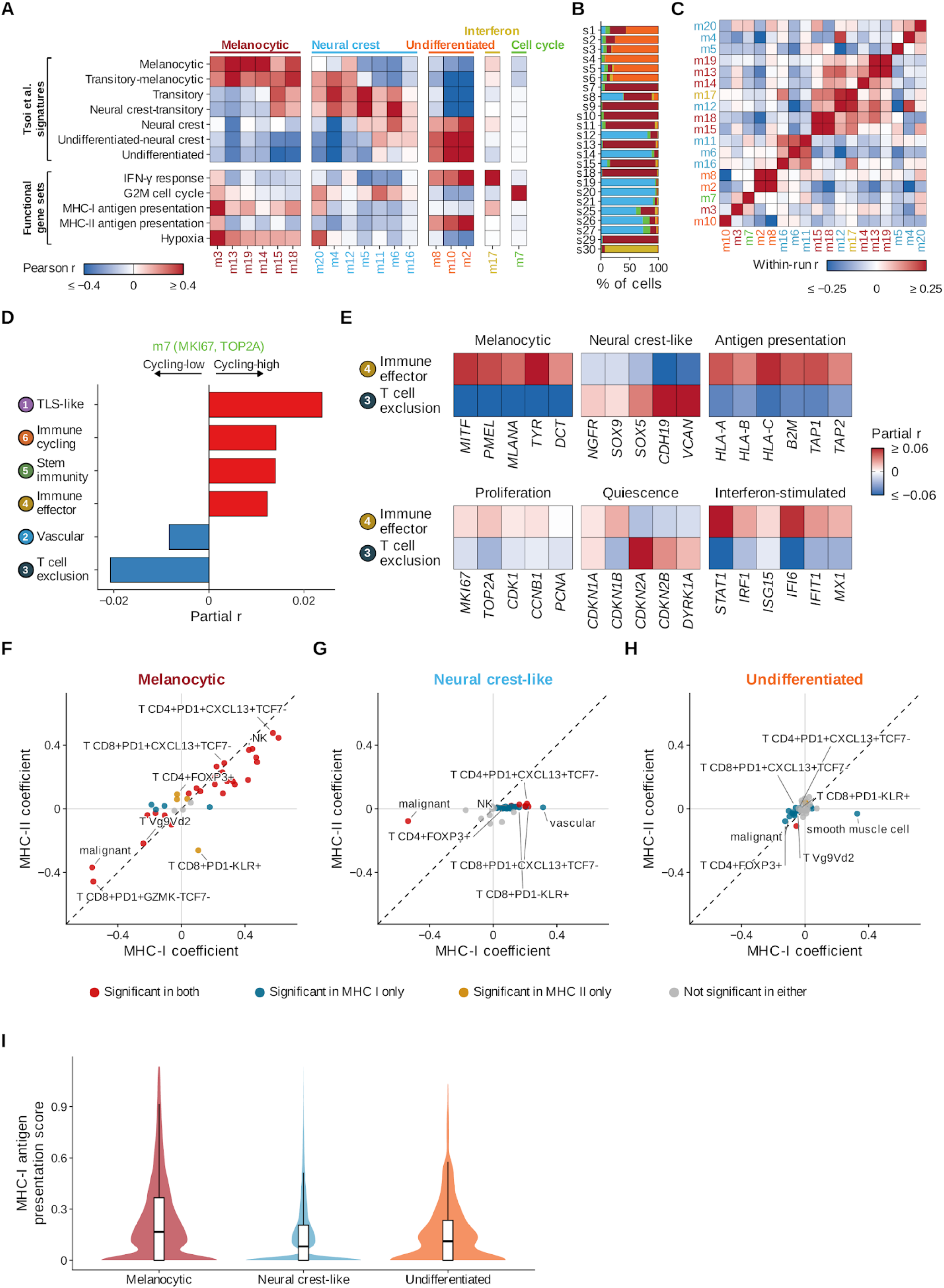
Malignant program annotation, program co-variation, antigen presentation, and the spatial context of antigen presentation. (A) Pearson correlation across malignant cells between each program score and the Tsoi et al. differentiation signatures and functional gene sets. Programs are grouped and colored by class as in Figure 6A. (B) Proportion of malignant cells in each sample assigned to each program class. (C) Within-sample correlation between malignant program scores, ordered by hierarchical clustering. Axis label color shows program class as in (A). (D) As in Figure 6B, for the m7 cell cycle program. (E) Partial correlation of curated melanocytic, neural crest-like, antigen presentation, proliferation, quiescence, and interferon-stimulated genes with immune effector hub density (top row of each block) and T cell exclusion hub density (bottom row) across malignant cells, with sample as a fixed effect. (F–H) Association of each cell type’s local density with the MHC class I (x axis) and class II (y axis) scores of nearby melanocytic (F), neural crest-like (G), and undifferentiated (H) malignant cells. Points show coefficients from linear models with sample as a fixed effect, colored by significance for both, one, or neither score (Benjamini-Hochberg FDR < 0.05). The dashed line is the identity line. (I) MHC class I score of malignant cells with no T cell within 200 µm, by malignant identity class.

**Figure S12.**
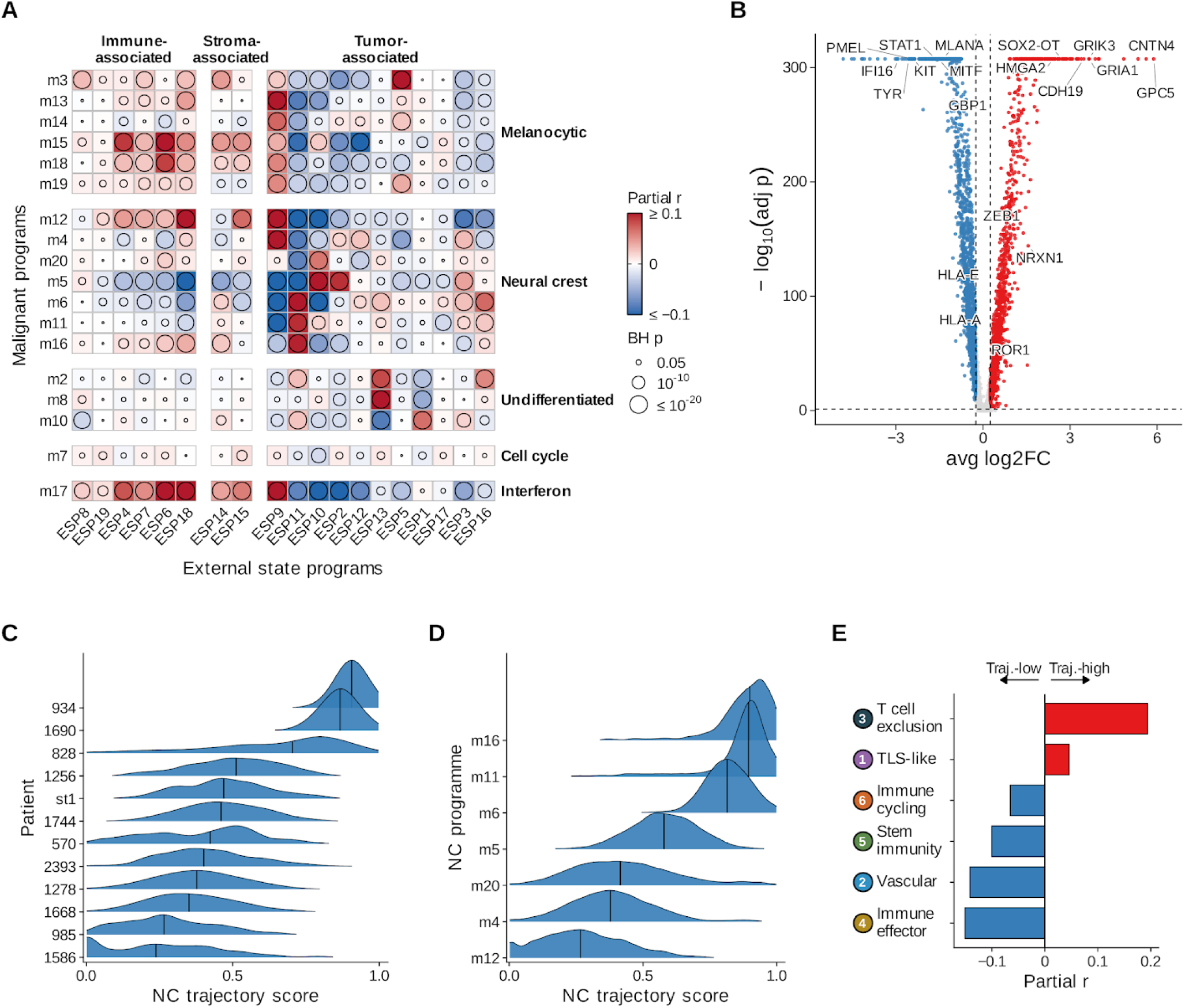
Spatial associations of malignant programs and the neural crest trajectory. (A) Associations between malignant program scores and ESP neighborhood usage across malignant cells. Tile color represents the partial correlation, with sample as a fixed effect. Circle area represents the −log10 Benjamini-Hochberg-adjusted p value. (B) Differential expression between m5 and m12 malignant cells. Red genes are higher in m5 and blue genes are higher in m12 (Bonferroni-adjusted p < 0.05 and |log2 fold change| ≥ 0.25). (C) Distribution of the neural crest trajectory score (Figure 6F) by patient, ordered by median. Vertical lines mark the medians. (D) Distribution of the neural crest trajectory score by neural crest/transitory program, ordered by median. Vertical lines mark the medians. (E) Partial correlation between the trajectory score and the local density of each hub across neural crest/transitory malignant cells, with sample as a fixed effect. Red bars are associated with the undifferentiated end and blue bars with the melanocytic end.

**Figure S13.**
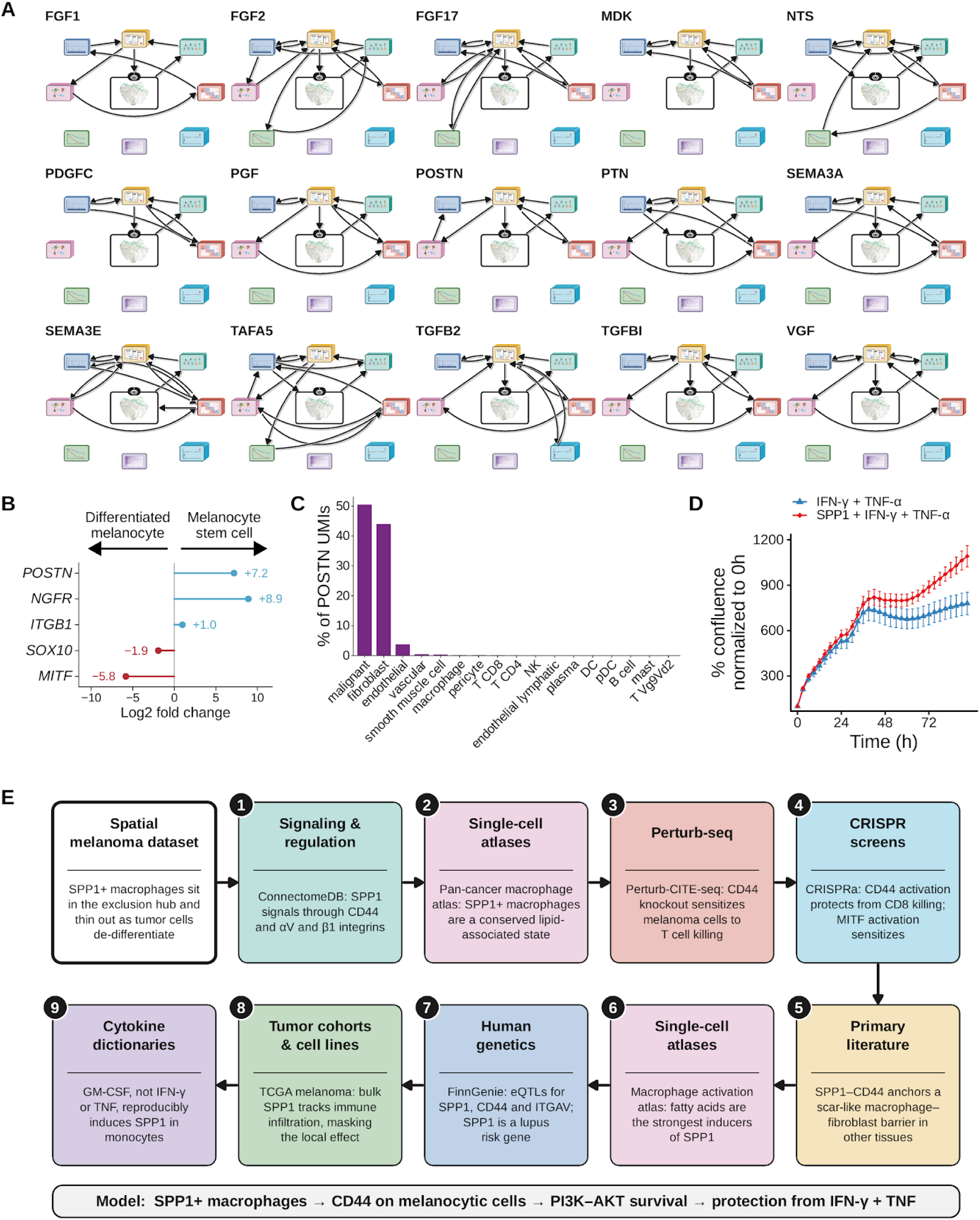
Melanoma Discovery Environment traces and experimental results. (A) Cross-dataset reasoning routes for the 15 ligands investigated in the second agent campaign, drawn as in Figure 7C. Cards are the classes of external resources of Figure 7A, in the same positions and colors. Arrows show the moves the agent made between them, starting from and returning to the spatial melanoma dataset. A move made more than once is drawn as a single arrow, and consecutive queries to the same resource class are drawn as one visit. The POSTN route is the one from the first campaign, shown with the order of its steps in Figure 7C. (B) Expression of POSTN, NGFR, ITGB1, SOX10 and MITF in melanocyte stem cells compared with differentiated (neonatal) melanocytes in a human melanocyte development atlas (Belote et al., 2021). The agent retrieved these values when the POSTN treatment result was returned to the Melanoma Discovery Environment. Values are the published log2 fold changes (two-sided Wilcoxon rank-sum test, Benjamini–Hochberg adjusted P < 0.05 for all five genes). Positive values are higher in melanocyte stem cells. (C) Share of POSTN UMIs in the fresh-frozen Slide-tags cohort contributed by each cell type. (D) Confluence of A375 melanoma cells treated with SPP1, IFN-γ, and TNF-α, measured by IncuCyte and normalized to 0 h. Points show the mean of n = 4 wells per condition across 3 independent experiments. (E) Cross-dataset reasoning from the enrichment of SPP1+ macrophages in the T cell exclusion hub, drawn as in Figure 7C.

